# Metabolic cycling of intracellular nitric oxide promotes phenotypic drug resistance in *Pseudomonas aeruginosa*

**DOI:** 10.64898/2026.12.18.775269

**Authors:** Varnith Bhat, Zachery R. Lonergan

## Abstract

Nitric oxide (NO) is a short-lived free radical with distinct roles in microbial communities, from host-pathogen interactions to rhizosphere colonization. While NO can serve as a signaling molecule and a key respiratory intermediate, it is also cytotoxic. Defining how microbes respond to NO will clarify these contrasting roles across ecosystems. To study the fate of NO within the cell, we developed an inducible NO delivery system in which rhamnose-induced β-galactosidase cleaves β-gal-NONOate to release NO intracellularly. Tunable intracellular NO production inhibited growth of several organisms, including the opportunistic pathogen *Pseudomonas aeruginosa*, in part by lowering membrane potential. *P. aeruginosa* detoxifies NO with two systems usually active in distinct metabolic contexts: nitric oxide reductase (NOR), part of the denitrification pathway, and Flavohemoglobin (Fhp), which is not directly coupled to respiration. We found both are required to mitigate intracellular NO toxicity. Dissecting this requirement revealed that nitrate, the oxidation product of Fhp-mediated detoxification, likely serves as a substrate for the dissimilatory nitrate reductase (NAR) of denitrification. This metabolic cycling combined with lower membrane potential permitted growth in the presence of aminoglycoside and fluoroquinolone antibiotics, whose uptake depends on heightened membrane potential. Organisms that can detoxify NO with Fhp but lack the denitrification pathway, including *Acinetobacter baumannii*, failed to grow under these conditions. These findings illustrate how converting intracellular NO into a respiratory substrate promotes metabolic cycling and couples NO detoxification to antibiotic resistance in denitrifying bacteria.

**Importance:** Nitric oxide (NO) is a reactive molecule that is critical yet toxic to microbes depending on context, but its short half-life has made knowing its fate within microbes challenging to follow. We developed a system that produces NO intracellularly and functions across several bacterial species, thereby permitting controlled NO release independent of the cell’s metabolism. By applying it to the opportunistic pathogen *Pseudomonas aeruginosa*, we found its two NO-detoxifying enzymes that are usually active in different contexts are both required for managing intracellular NO: the product of one enzyme is a likely substrate for the pathway that includes the other. Even though this NO depolarizes the cellular membrane, its metabolic cycling is critical for sustained growth in the presence of certain antibiotics. This phenotypic drug resistance only occurs in organisms that can complete the metabolic cycle. Therefore, the consequences of NO within a cell are highly sensitive to metabolic context.

## Introduction

Nitric oxide (NO) is a free-radical gas that possesses distinct roles influencing multiple features of microbial life, such as colonization dynamics, intercellular communication, and stress responses [1]. Microbial-derived NO sources include production from specialized bacterial nitric oxide synthase (bNOS) enzymes found primarily in Firmicutes [2], but widespread metabolic pathways also utilize NO independent of bNOS [3]. A major microbial metabolic pathway incorporating NO is the respiratory dentification pathway, where the stepwise reduction of N-oxides includes NO as a critical intermediate. A well-known denitrifying organism is the facultative anaerobe and Gram-negative bacterium *Pseudomonas aeruginosa*. *P. aeruginosa* is an opportunistic pathogen often associated with chronic infections related to cystic fibrosis, burn wounds, and urinary tract infections [4, 5]. *P. aeruginosa* also forms biofilms that can be metabolically heterogenous; cells on the exterior have access to oxygen and aerobically respire, but this oxygen is limited within biofilm cores [6]. Oxygen can be further restricted by the activity of immune cells and limited diffusion through biological matrices [7, 8]. In the absence of oxygen, *P. aeruginosa* can instead utilize denitrification for cellular respiration [9]. The complete denitrification pathway initiates with nitrate (NO_3_^-^) reduction to nitrite (NO_2_^-^) by the dissimilatory Nitrate Reductase (NAR) complex, followed NO_2_^-^ reduction to NO by the Nitrite Reductase (NIR) complex. This NO is then reduced by the Nitric Oxide Reductase (NOR) complex to nitrous oxide (N_2_O). Since NO accumulation can be toxic for the cell, NOR-mediated NO reduction is a critical step for efficient denitrification to proceed [10, 11]. When *P. aeruginosa* is denitrifying, NOR provides the added benefit of detoxifying NO that comes from outside the cell [12], which could include NO produced by the host immune system to intoxicate bacterial pathogens [13]. Loss of *nor* results in decreased persistence in chronic infection models [14], demonstrating NOR is a vital enzyme complex for NO metabolism in *P. aeruginosa* in denitrifying conditions.

In addition to NOR-mediated NO transformations, *P. aeruginosa* possesses a second widespread NO-transforming enzyme named Flavohemoglobin (Fhp; Hmp in other organisms) that primarily oxidizes NO to NO_3_^-^ in the presence of oxygen but can also reduce NO to N_2_O in the absence of oxygen [12, 15]. In *P. aeruginosa* and other organisms, Fhp is critical for detoxifying NO from the extracellular environment [15–17]. Specifically, Fhp protects bacteria from NO derived from the host immune system and is essential for virulence of many bacterial pathogens, which underscores its importance for NO detoxification [18]. However, the contribution and consequences of Fhp managing intracellularly sourced NO in *P. aeruginosa* is unresolved.

While *P. aeruginosa* can use both Fhp and NOR to detoxify NO, the context for using each system is generally considered distinct, where NOR activity is coupled to anaerobic growth and Fhp activity is coupled to aerobic growth and non-growth survival [11, 12, 15, 19]. [6]. However, this distinction is confounded by the metabolic flexibility and heterogeneity of *P. aeruginosa*. For example, *P. aeruginosa* can produce intracellular NO via denitrification even when growing aerobically in certain contexts [20, 21], and *P. aeruginosa* can utilize denitrification enzymes alongside Fhp to detoxify extracellular NO when respiring aerobically [22]. Isotopic fingerprinting measurements of N_2_O produced by *P. aeruginosa* further confirms that NOR and Fhp can be active simultaneously [12]. Finally, NO itself is incredibly short-lived and possesses a biological half-life on the order of seconds [23], so constraining its production in the context of this dynamic metabolism is challenging using traditional NO delivery methods. Therefore, new approaches are needed to interrogate how *P. aeruginosa* manages NO with two distinct systems.

Considering the central role of NO in microbial growth and survival, we hypothesized that *P. aeruginosa* integrates its NO transforming systems in a coordinated response with downstream consequences on bacterial metabolism. Here, we begin to test this hypothesis by developing a controllable intracellular NO delivery platform to resolve how competing NO-transforming enzymes influence microbial growth and survival.

## Results

### Engineering controlled release of intracellular NO in bacteria

NO is a short-lived free radical, and traditional methods to study its effects typically use unstable NO donor molecules that have limited utility to dissect molecular mechanisms underlying NO sensing [24]. To control release of NO and precisely study its effects intracellularly, we adapted a hydrolysable NO donor molecular scaffold by coupling its utilization with a chromosomally integrated hydrolysis system **(Fig. 1A)**. The molecular scaffold, β-gal-NONOate, is a stable, glycosylated diazeniumdiolate and is a substrate to the native *Escherichia coli* enzyme β-galactosidase, where cleavage of β-gal-NONOate by β-galactosidase releases NO [25]. *E. coli* DH5α harboring a constitutively expressed, plasmid based *lacZ*, which is the gene encoding β-galactosidase, demonstrates significant growth inhibition when supplemented with β-gal-NONOate **(Supp. Fig. 1).** To tightly control *lacZ* induction, we made use of the *E. coli* P_rhaBAD_ rhamnose inducible promoter system, which provides efficient control of gene expression in *P. aeruginosa* [26]. We combined this inducible control system (P_rhaBAD_-*lacZ*) with chromosomal integration at the *att*Tn7 site to ensure each cell possesses only one copy of the system that allows for greater tunability **(Fig. 1A).**

**Figure 1.**
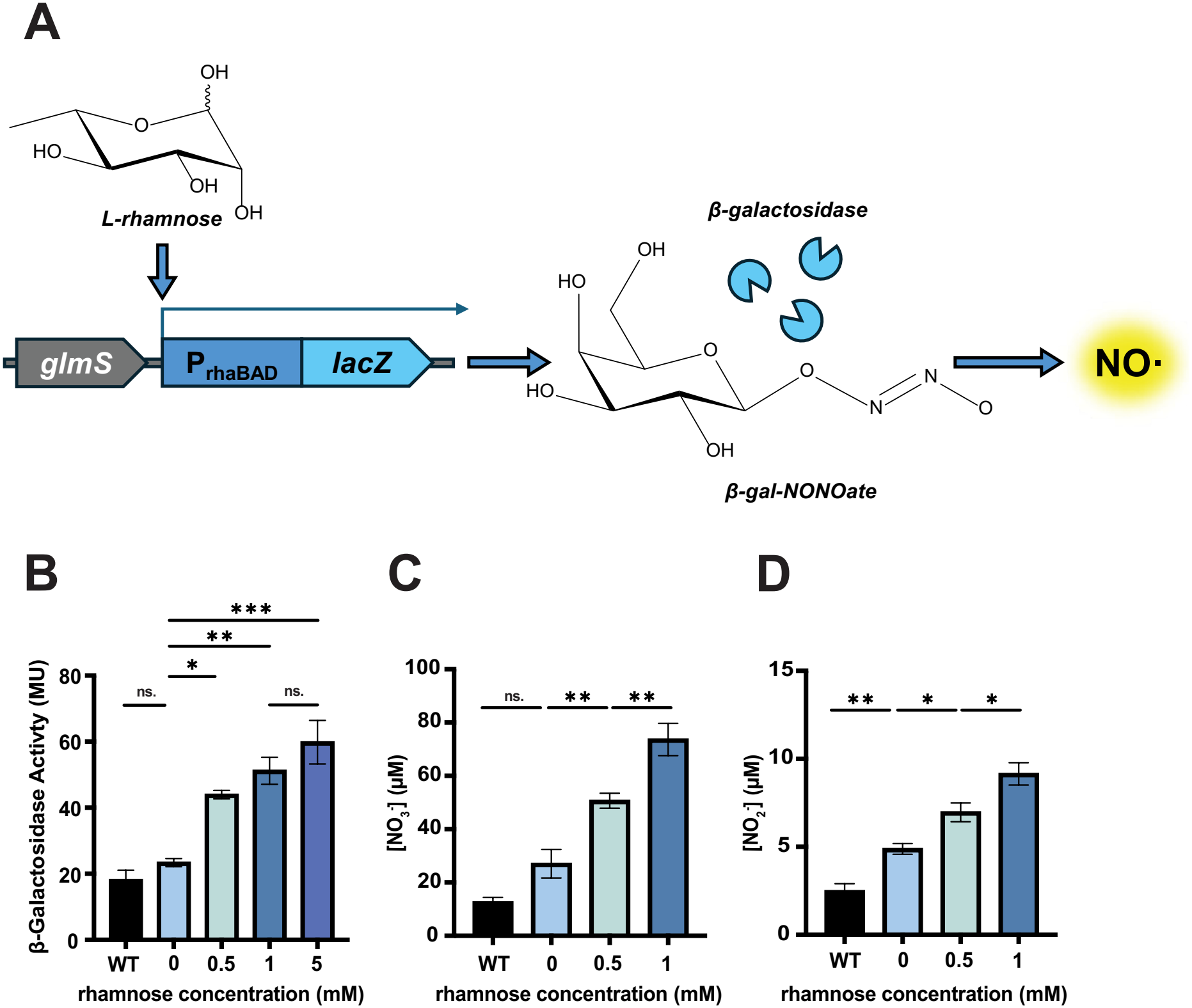
A rhamnose inducible β-galactosidase and β-gal-NONOate system delivers intracellular NO in *P. aeruginosa*. **(A)** Schematic of intracellular NO delivery by an inducible β-galactosidase and β-gal-NONOate. Rhamnose induces expression of *lacZ* under the *E. coli rhaBAD* promoter. The P_rhaBAD_-*lacZ* construct is integrated into the *P. aeruginosa attTn7* site, downstream of *glmS*. **(B)** β-galactosidase activity reported in Miller Units (MU) after induction of wildtype (WT) *P. aeruginosa* PA14 and *P. aeruginosa* PA14 +*lacZ* with 0mM, 0.5mM, 1mM and 5mM L-rhamnose. n = 4 biological replicates, mean +/- standard error of mean (S.E.M) **(C)** Nitrate (NO_3_^-^) concentrations, as measured by V(III) catalyzed Griess assay, of WT *P. aeruginosa* PA14 and *P. aeruginosa* PA14 +*lacZ* with 0mM, 0.5mM and 1mM L-rhamnose and 1mM β-gal-NONOate. n = 3 biological replicates, mean +/- S.E.M **(D)** Nitrite (NO_2_^-^) concentrations from Griess assay of *P. aeruginosa* PA14 and *P. aeruginosa* PA14 +*lacZ* with 0mM, 0.5mM and 1mM L-rhamnose and 1mM β-gal-NONOate. n = 3 biological replicates, mean +/- S.E.M.

To determine whether the genome-integrated inducible *lacZ* results in sufficient β-galactosidase activity in *P. aeruginosa* strain PA14 (*P. aeruginosa +lacZ*), we assessed the ability of induced β-galactosidase to degrade a known substrate ONPG [27]. As rhamnose concentrations increase, β-galactosidase activity increases, ensuring precise control of enzyme activity with our inducer **(Fig. 1B)**. As there was no appreciable difference in enzyme activity between 1mM and 5mM rhamnose, we continued to use 1mM rhamnose as the upper limit of inducer concentration.

We next set out to determine if addition of β-gal-NONOate results in intracellular NO production. When exposed to NO, *P. aeruginosa* can utilize Fhp-mediated detoxification to produce NO_3_^-^, which can be further reduced to (NO_2_^-^; these metabolites can then be exported extracellularly [28]. We measured the concentration of those metabolites in cell-free supernatants as a proxy for intracellular NO production by chemically converting NO_3_^-^ and NO_2_^-^ into a detectable azo dye. We found that as rhamnose concentrations increase, the amount of NO_3_^-^ and NO_2_^-^ also increased **(Fig. 1C-D)**. Thus, NO concentrations increase alongside rhamnose concentrations, indicating that NO delivery can be effectively controlled by titrating rhamnose and β-gal-NONOate.

### Controlled intracellular NO production inhibits bacterial growth

With the ability to control intracellular NO release, we wondered whether this NO alters growth of *P. aeruginosa*. Therefore, growth was monitored for wildtype (WT) *P. aeruginosa +lacZ* in β-gal-NONOate and varying concentrations of rhamnose **(Fig. 2A)**. Addition of rhamnose and β-gal-NONOate significantly reduced the growth of *P. aeruginosa +lacZ*, with maximal growth inhibition occurring with the addition of 0.5mM rhamnose. The presence of β-gal-NONOate did not alter growth, as only addition of varying concentrations of rhamnose elicited dose-dependent growth inhibition. Addition of rhamnose alone does not cause a growth defect **(Supp. Fig. 2A).**

**Figure 2.**
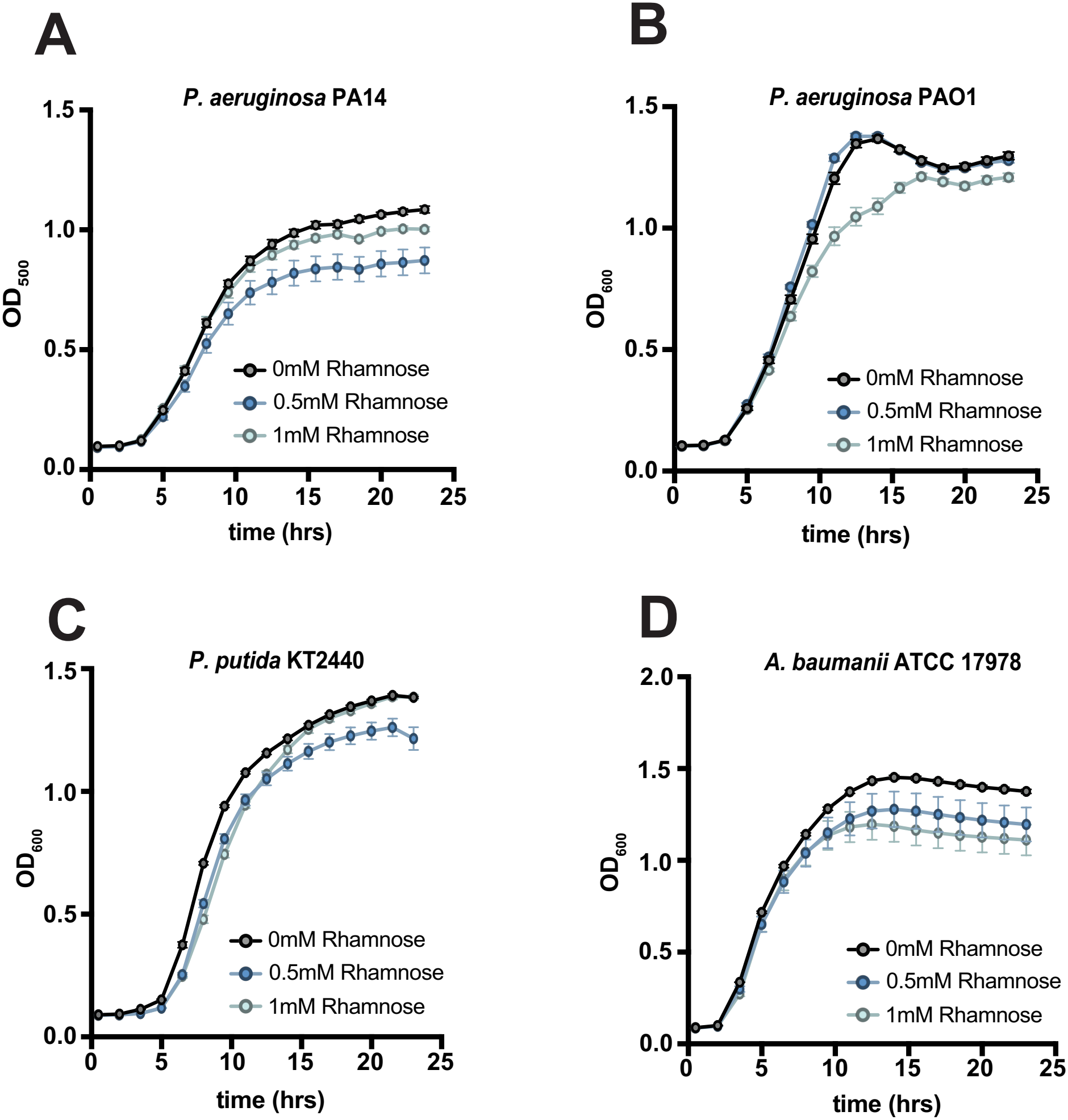
β-gal-NONOate induced intracellular NO inhibits growth across multiple bacterial species. **(A)** Growth monitored by absorbance at 500 nm of *P. aeruginosa* PA14 +*lacZ* in LB, supplemented with 0mM, 0.5mM and 1mM L-rhamnose and 1mM β-gal-NONOate. n = 3 biological replicates, mean +/- S.E.M. **(B)** Growth monitored by absorbance at 600 nm of *P. aeruginosa* PAO1 +*lacZ* in LB, supplemented with 0mM, 0.5mM and 1mM L-rhamnose and 1mM β-gal-NONOate. n = 3 biological replicates, mean +/- S.E.M. **(C)** Growth monitored by absorbance at 600 nm of *P. putida* KT2440 +*lacZ* in LB, supplemented with 0mM, 0.5mM and 1mM L-rhamnose and 1mM β-gal-NONOate. n = 3 biological replicates, mean +/- S.E.M. **(D)** Growth monitored by absorbance at 600 nm of *A. baumannii* ATCC 17978 +*lacZ* in LB, supplemented with 0mM, 0.5mM and 1mM L-rhamnose and 1mM β-gal-NONOate. n = 3 biological replicates, mean +/- S.E.M.

To interrogate the broad utility of our system with applicability to these habitats, we assessed the ability of intracellular NO to alter the growth dynamics of multiple bacterial species that inhabit a variety of ecosystems. First, we integrated our NO production system into the chromosome of the denitrifying organism *P. aeruginosa* strain PAO1, which is another widely used, virulent laboratory *P. aeruginosa* strain [29]. Addition of varying concentrations of rhamnose in the presence of β-gal-NONOate inhibited bacterial growth, with 1mM rhamnose inducing maximal growth inhibition **(Fig. 2B).**

We then integrated our system into the *Pseudomonas putida* chromosome, which is a soil bacterium and rhizosphere colonizer. While most *Pseudomonas* genus members can produce NO intracellularly via denitrification, this strain of *P. putida* (KT2440) does not denitrify but can still sense and respond to NO and possesses an Fhp homolog [12, 30]. We found induction of intracellular NO also inhibits growth of *P. putida* **(Fig. 2C).** To expand the utility of our system outside of the *Pseudomonas* genus, we integrated our system into the chromosome of the obligate aerobe and opportunistic pathogen *Acinetobacter baumannii*. Intracellular NO inhibits growth of *A. baumannii* **(Fig. 2D)**. Addition of rhamnose alone did not inhibit growth, and β-gal-NONOate alone does not account for growth inhibition **(Supp. Fig. 2B-D).** Collectively our results demonstrate that intracellular NO is sufficient to inhibit growth in multiple bacterial species and highlights the wide-scale utility of our system. Using this system, we were also empowered to define the consequences of intracellular NO on *P. aeruginosa*.

### Fhp and NOR possess distinct roles in intracellular NO detoxification

*P. aeruginosa* possesses two known mechanisms to directly detoxify NO. The first is Flavohemoglobin (Fhp; Hmp in other organisms) that oxides NO to NO_3_^-^ or reduces NO to N_2_O in oxic or anoxic environments, respectively [31]. The second is the Nitric Oxide Reductase (NOR) enzyme complex that reduces NO to N_2_O [32]. NOR typically functions alongside other denitrification enzymes to couple NO reduction with energy conservation for anaerobic growth [33]. While the physiological conditions when Fhp and NOR are generally distinct, the two can also be active simultaneously in certain circumstances [12, 22]. Therefore, we sought to resolve how these distinct NO detoxification systems manage intracellular NO in *P. aeruginosa*. We integrated our system into strains genetically inactivated for *fhp* (Δ*fhp*)*, nor* (Δ*norCB*) or both detoxification systems (Δ*fhp* Δ*norCB*). Growth was monitored in these strains following *lacZ* induction in the presence of β-gal-NONOate to facilitate intracellular NO release based on optimized conditions in WT *P. aeruginosa* **(Fig. 1)**. The Δ*norCB* and Δ*fhp* Δ*norCB* strains exhibited the greatest inhibition in growth, while Δ*fhp* demonstrated intermediate growth inhibition compared to WT *P. aeruginosa* +*lacZ*, indicating that both enzymes are required, in varying degrees, to combat intracellular NO stress **(Fig. 3A).**

**Figure 3.**
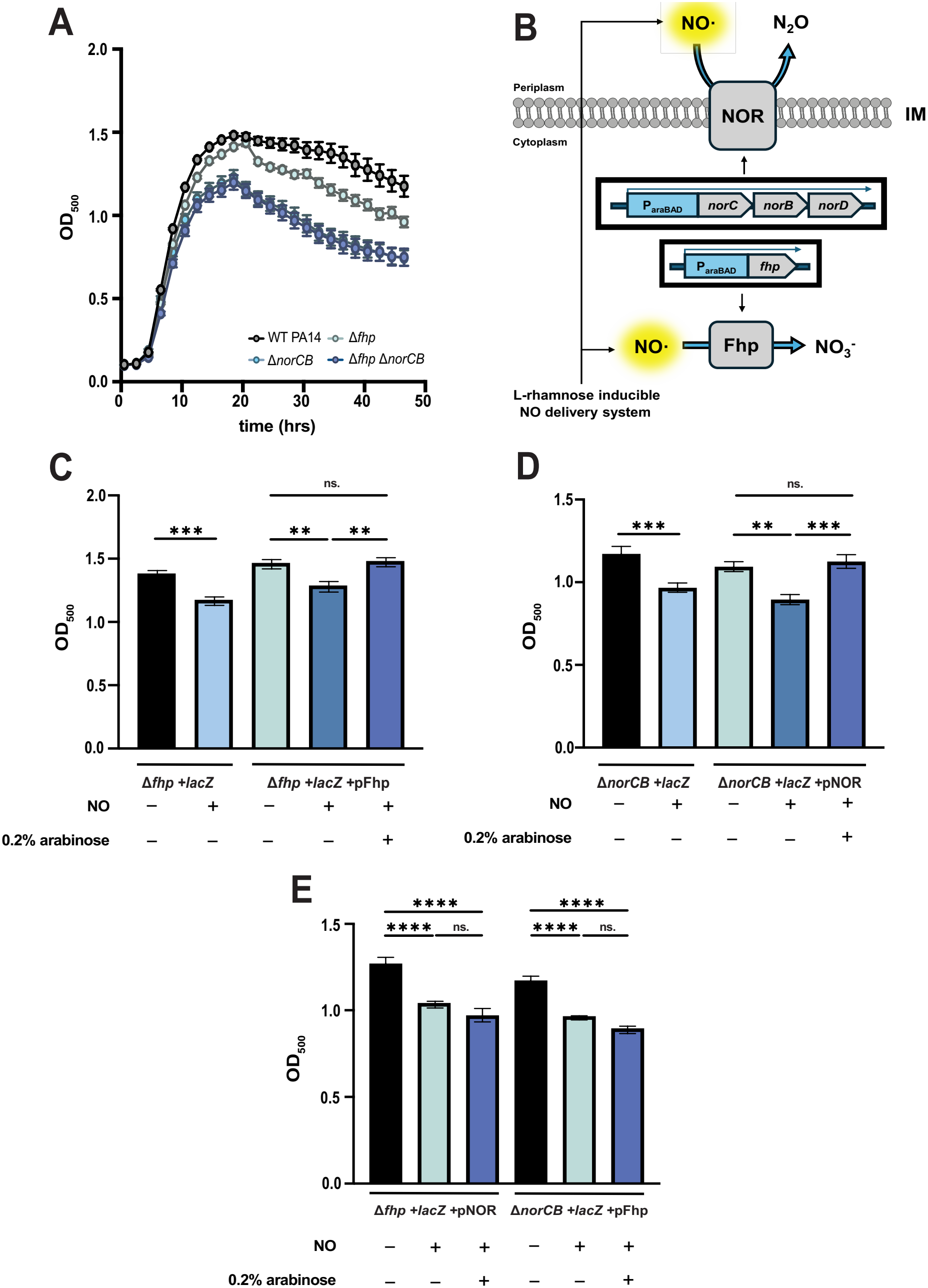
Fhp and NOR possess distinct roles in intracellular NO detoxification. **(A)** Growth monitored by absorbance at 500 nm of *P. aeruginosa* PA14 +*lacZ,* Δ*fhp* +*lacZ*, Δ*norCB* +*lacZ,* and Δ*norCB-*Δ*fhp* +*lacZ* in LB, supplemented with 0.5mM L-rhamnose and 1mM β-gal-NONOate. n = 3 biological replicates, mean +/- S.E.M. **(B)** Schematic of arabinose-inducible (*araC-*P_araBAD_) *fhp* and *norCBD* operon (encoding the NOR complex) working concurrently with rhamnose-inducible NO delivery system; IM = inner membrane. **(C)** Growth yield of *P. aeruginosa* Δ*fhp* +*lacZ* complemented with P_araBAD_-*fhp* after 20 hours of exposure, represented by absorbance at 500 nm. Strains were treated with 0.5mM L-rhamnose and 1mM β-gal-NONOate (NO), 0.2% arabinose, or a combination of both treatments. n = 3 biological replicates, mean +/- S.E.M. **(D)** Growth yield of *P. aeruginosa* Δ*norCB* +*lacZ* complemented with P_araBAD_-*norCBD* after 40 hours of exposure, represented by absorbance at 500 nm. Strains were treated with 0.5mM L-rhamnose and 1mM β-gal-NONOate (NO), 0.2% arabinose, or a combination of both treatments. n = 3 biological replicates, mean +/- S.E.M. **(E)** Growth yield of *P. aeruginosa* Δ*fhp* +*lacZ* complemented with P_araBAD_-*norCBD* and of Δ*norCB* +*lacZ* complemented with P_araBAD_-*fhp* after 40 hours of exposure, represented by absorbance at 500 nm. n = 3 biological replicates, mean +/- S.E.M. n.s - not significant, ** p < 0.01, *** p < 0.001, **** p < 0.0001 one-way ANOVA with Tukey multiple comparisons with relevant comparisons depicted.

Our observation that both NOR and Fhp contribute to intracellular NO detoxification led us question whether controlled expression of each detoxification system is sufficient to alleviate this toxicity. To further elucidate the roles of these enzymes, we developed additional tools to control the expression of *fhp* and *nor*. To do so, we engineered arabinose-inducible *fhp* and *norCBD* constructs that were transformed into *P. aeruginosa* [34]. By placing these genes under different controllable promoters in our rhamnose-inducible *lacZ* background, we can simultaneously tune detoxification systems alongside intracellular NO release to ask questions about the relative importance of each system **(Fig. 3B)**. Induced expression of *norCBD* or *fhp* in their respective mutant backgrounds rescued their NO-dependent growth defects **(Fig. 3C-D, Supp. Fig. 3A-B).** Surprisingly, reciprocal induced expression of *norCBD* in Δ*fhp +lacZ* or *fhp* in Δ*norCB +lacZ* failed to rescue intracellular NO growth defects **(Fig. 3E, Supp. Fig. 3C-D).** These results demonstrate both NOR and Fhp are necessary for intracellular NO detoxification, but they each have distinct roles in combatting NO stress independent of gene expression, suggesting a broader integration of NO detoxification systems with cellular physiology that we sought to identify.

### Intracellular NO reduces bacterial membrane potential that alters antibiotic resistance

While both Fhp and NOR possess the ability to detoxify NO, they encounter NO in different cellular contexts. Fhp is equipped to rapidly detoxify cytoplasmic NO, while NOR utilizes periplasmic NO as an electron acceptor as a part of a larger respiratory chain. Even though NO can promote respiration through denitrification, its highly reactive nature can alter rates of cellular respiration by direct interaction with respiratory enzymes and cytochrome oxidases [35]. Since we observed that intracellular NO release can inhibit bacterial growth **(Fig. 2)**, we wondered whether respiration is significantly altered in these conditions. A key feature of respiration is the generation of a proton gradient that results in a measurable membrane potential that is necessary for energy conservation, and alterations in this membrane potential can be used as a readout for altered respiration [36]. Therefore, we hypothesized that intracellular NO alters the bacterial membrane potential (ΔΨ) in *P. aeruginosa*. To test this, we measured membrane potential in WT *P. aeruginosa +lacZ* induced with NO **(Fig. 4A).** Addition of the known membrane potential decoupler CCCP abolished membrane potential **(Fig. 4A)**. Membrane potential is significantly reduced in conditions where intracellular NO is induced **(Fig. 4A)**. Addition of rhamnose or β-gal-NONOate alone does not account for the membrane depolarization **(Supp. Fig. 4A).** This finding suggested that the NO-mediated decrease in membrane potential likely contributes to the growth inhibition observed in *P. aeruginosa*.

**Figure 4.**
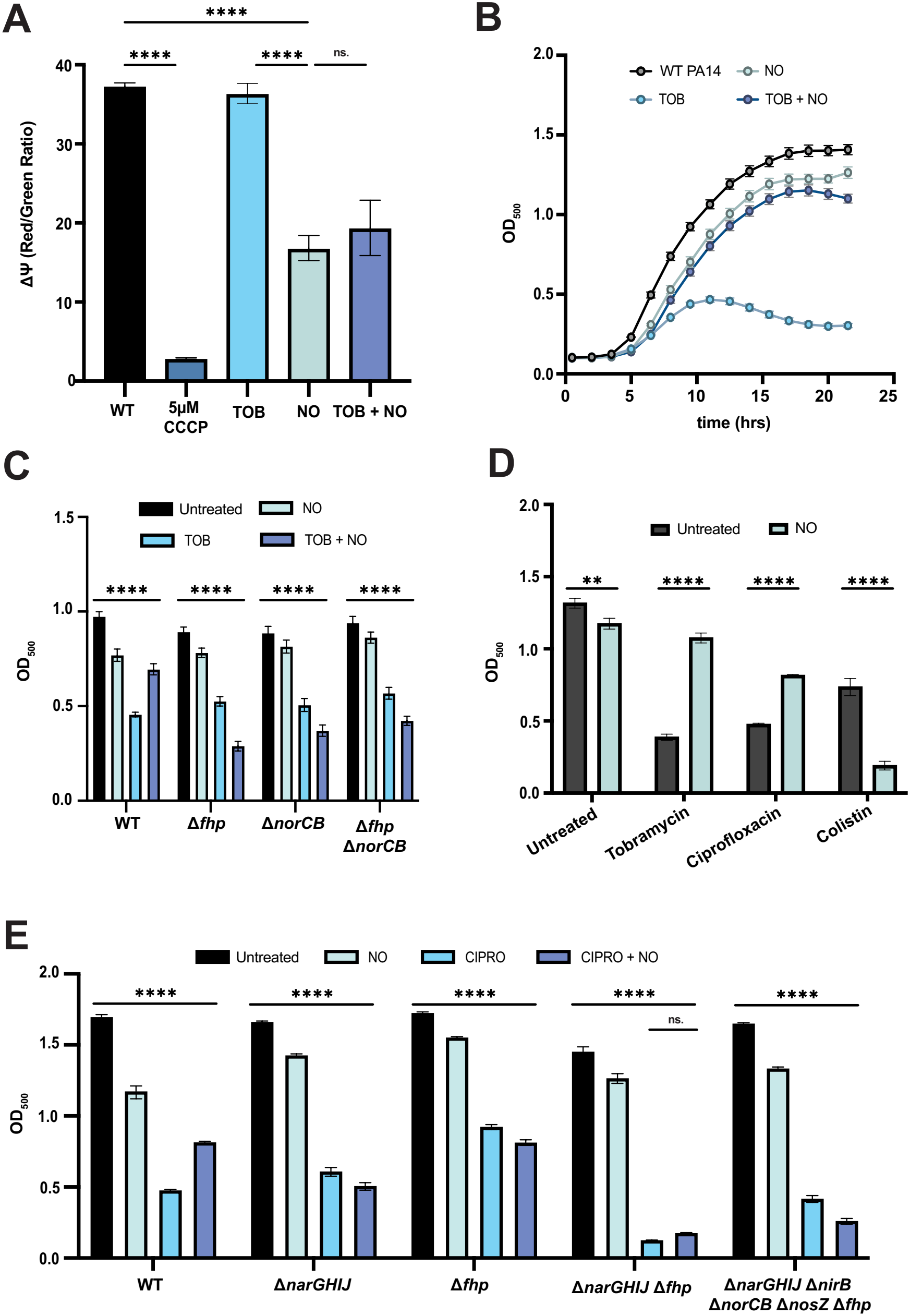
Intracellular NO-induced membrane depolarization contributes to antibiotic resistance and promotes denitrification in oxic conditions. **(A)** Membrane potential (ΔΨ), reported as the red/green ratio of DiOC_2_(3), of WT *P. aeruginosa* PA14 and PA14 +*lacZ* GentS supplemented with 1 μg/mL tobramycin (TOB), 0.5 mM L-rhamnose and 1 mM β-gal-NONOate (NO), or a combination of both (TOB + NO). n = 3 biological replicates, mean +/- S.E.M. **(B)** Growth monitored by absorbance at 500 nm of *P. aeruginosa* +*lacZ* GentS in LB, supplemented with 1 μg/mL tobramycin (TOB), 0.5 mM L-rhamnose and 1 mM β-gal-NONOate (NO), or a combination of both (TOB + NO). n = 3 biological replicates, mean +/- S.E.M. **(C)** Growth yield of *P. aeruginosa +lacZ*, Δ*fhp* +*lacZ*, Δ*norCB* +*lacZ*, and Δ*fhp* Δ*norCB* +*lacZ* after 10 hours of exposure, represented by absorbance at 500 nm. Strains were supplemented with 1 μg/mL tobramycin (TOB), 0.5 mM L-rhamnose and 1 mM β-gal-NONOate (NO), or a combination of both (TOB + NO). n = 3 biological replicates, mean +/- S.E.M. **** p < 0.0001 one-way ANOVA with Tukey multiple comparisons **(D)** Growth yield of *P. aeruginosa* +*lacZ,* supplemented with 1 μg/mL tobramycin, 0.02 μg/mL ciprofloxacin, or 0.3 μg/mL colistin, after 20 hours of exposure, represented by absorbance at 500 nm. n = 3 biological replicates, mean +/- S.E.M. ** p < 0.01, **** p < 0.0001 student’s T-test **(E)** Growth yield of *P. aeruginosa +lacZ*, Δ*narGHIJ* +*lacZ*, Δ*fhp* +*lacZ*, Δ*narGHIJ* Δ*fhp* +*lacZ*, and Δ*narGHIJ* Δ*nirS* Δ*norCB* Δ*nosZ* Δ*fhp* +*lacZ* after 20 hours of exposure, represented by absorbance at 500 nm. Strains were supplemented with 0.02μg/mL ciprofloxacin (CIPRO), 0.5 mM L-rhamnose and 1 mM β-gal-NONOate (NO), or a combination of both (CIPRO + NO). n = 3 biological replicates, mean +/- S.E.M. **** p < 0.0001 one-way ANOVA with Tukey multiple comparisons; all multiple comparisons were significant, except for the difference between CIPRO and CIPRO + NO of Δ*narGHIJ* Δ*fhp* +*lacZ*, which was not significant.

For bacterial pathogens including *P. aeruginosa*, changes in respiration can impact the effectiveness of antibiotics, with decreased respiratory rates correlating with increased antibiotic tolerance [6, 37]. Bacterial uptake of tobramycin and other aminoglycoside antibiotics is an energy-dependent process, requiring an electrochemical gradient [38]. Therefore, we wondered whether NO-mediated modulation of membrane potential altered *P. aeruginosa* growth in the presence of clinically relevant antibiotics. To test this, we induced intracellular NO release in WT *P. aeruginosa +lacZ* in media containing tobramycin **(Fig. 4B).** Addition of tobramycin alone strongly inhibited bacterial growth but did not alter membrane potential **(Fig. 4A-B).** Surprisingly, when tobramycin exposure was combined with intracellular NO production, bacterial growth was restored **(Fig. 4B)**. These findings demonstrate that intracellular NO promotes growth in the presence of tobramycin in *P. aeruginosa*, which we refer to here as phenotypic antibiotic resistance [39].

While NO can promote phenotypic resistance to antibiotics like tobramycin, it can still inhibit bacterial growth **(Fig. 2)**. As both Fhp and NOR as essential in responding to intracellular NO stress **(Fig. 3A)**, we wanted to determine whether their activities were essential in balancing the contrasting cytotoxic and cytoprotective nature of NO that we observed. Therefore, we tested the effects of tobramycin, intracellular NO, or a combination of both treatments on growth of Δ*fhp +lacZ*, Δ*norCB +lacZ*, and Δ*fhp-*Δ*norCB +lacZ* (**Fig. 4C, Supp. Fig. 4C-E)**. Even though sensitivity to tobramycin varied dependent on genotype **(Supp Fig. 4C-E),** strains lacking either *fhp* or *nor* are unable to recover in the combined presence of NO and tobramycin **(Fig. 4C)**, demonstrating that both detoxification enzymes are essential for managing intracellular NO in a manner that promotes growth in the presence of tobramycin.

Knowing that intracellular NO depolarizes the bacterial cell membrane and diminishes the antimicrobial effects of tobramycin **(Fig. 4A-B)**, we hypothesized that this effect may confer resistance other antibiotics requiring energy-dependent uptake. We measured growth of *P. aeruginosa +lacZ* in the presence of ciprofloxacin and colistin, in addition to tobramycin **(Fig. 4D**, **Fig. 5A, Supp. Fig. 4B)**. Ciprofloxacin is a fluoroquinolone that enters the cell in an energy-dependent manner [40]. Consistent with our results with tobramycin, intracellular NO production improved growth of *P. aeruginosa* in the presence of ciprofloxacin **(Fig. 4D**, **Fig. 5A)**. Conversely, colistin is a polymyxin that does not depend on membrane potential for uptake, so we hypothesized endogenous NO would not influence colistin sensitivity [41]. We saw that intracellular NO further diminished growth when combined with colistin **(Fig. 4D, Supp. Fig. 4B)**. Thus, membrane depolarization resulting from intracellular NO production confers resistance to aminoglycoside and fluoroquinolone antibiotics in *P. aeruginosa*.

**Figure 5.**
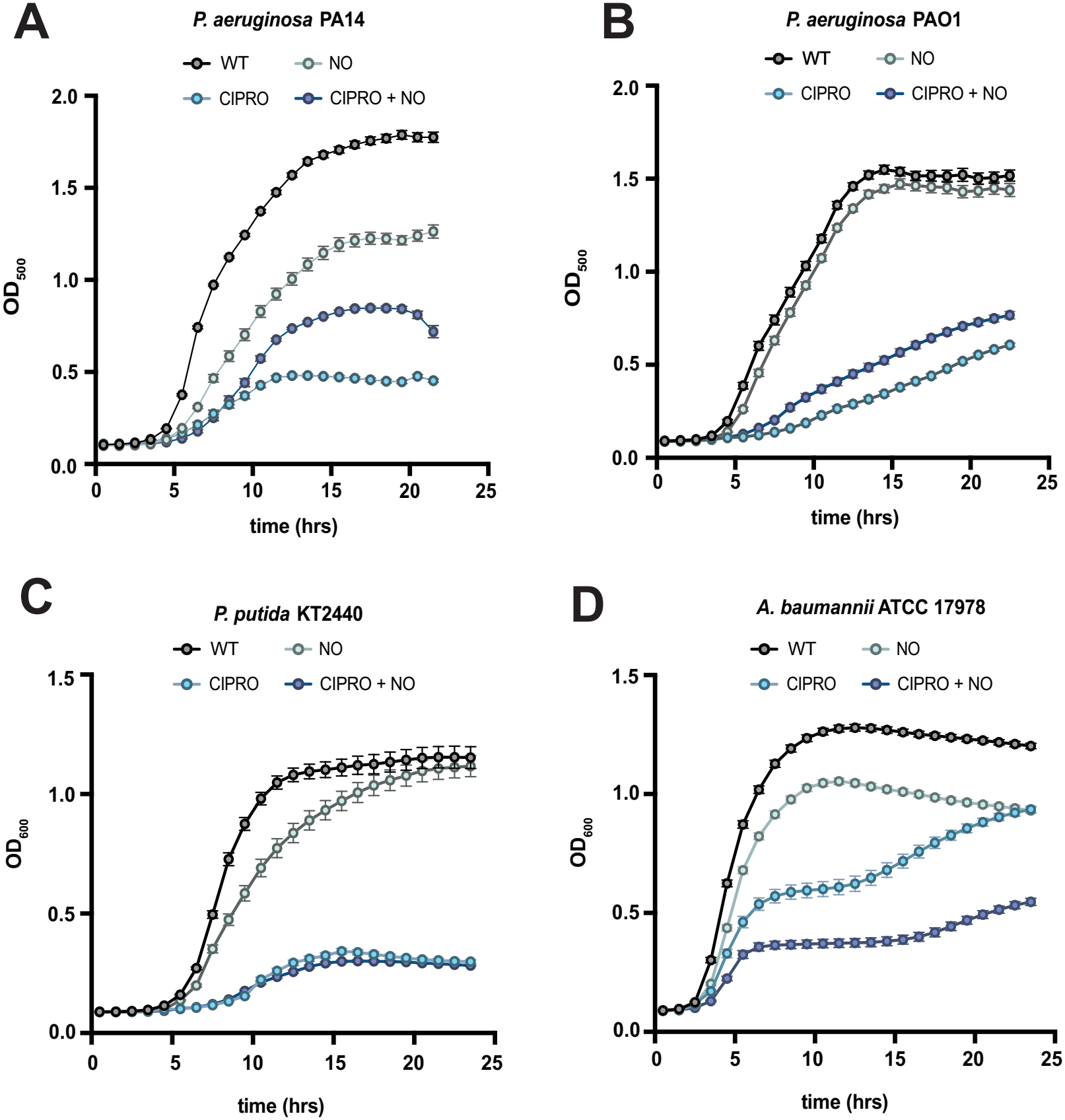
*P. aeruginosa* is uniquely able to metabolically cycle NO to promote phenotypic antibiotic resistance to ciprofloxacin. **(A)** Growth monitored by absorbance at 500 nm of WT *P. aeruginosa* strain PA14 +*lacZ* GentS in LB, supplemented with 0.02μg/mL ciprofloxacin (CIPRO), 0.5 mM L-rhamnose and 1 mM β-gal-NONOate (NO), or a combination of both (CIPRO + NO). n = 3 biological replicates, mean +/- S.E.M. **(B)** Growth monitored by absorbance at 600 nm of WT *P. aeruginosa* strain PAO1 +*lacZ* in LB, supplemented with 0.02μg/mL ciprofloxacin (CIPRO), 0.5 mM L-rhamnose and 1 mM β-gal-NONOate (NO), or a combination of both (CIPRO + NO). n = 3 biological replicates, mean +/- S.E.M. **(C)** Growth monitored by absorbance at 600 nm of WT *P. putida* strain KT2440 +*lacZ* in LB, supplemented with 0.02μg/mL ciprofloxacin (CIPRO), 0.5 mM L-rhamnose and 1 mM β-gal-NONOate (NO), or a combination of both (CIPRO + NO). n = 3 biological replicates, mean +/- S.E.M. **(D)** Growth monitored by absorbance at 600 nm of *A. baumannii* ATCC 17978 +*lacZ* in LB, supplemented with 0.02 μg/mL ciprofloxacin (CIPRO), 0.5mM L-rhamnose and 1mM β-gal-NONOate (NO), or a combination of both (CIPRO + NO). n = 3 biological replicates, mean +/- S.E.M.

### Coordinated NO detoxification networks promote growth in the presence of antibiotics

Our findings revealed intracellular NO promotes *P. aeruginosa* growth in the presence of clinically relevant antibiotics by influencing membrane energetics. We questioned what mechanisms, if any, exist to allow *P. aeruginosa* to actively resist the presence of different antibiotics and nitrosative stress. Given our observations that Fhp and NOR work is distinct manners to combat NO (**Fig. 3A**) and are essential in mediating the resistance to tobramycin (**Fig. 4C**), we wondered whether these enzymes coordinated to contribute to growth when the cell is exposed to NO in the presence of antibiotics. In oxic environments, Fhp detoxifies NO by oxidizing it into NO_3_^-^ that increases when we induce intracellular NO **(Fig. 1C)**, so we hypothesized that this Fhp-derived NO_3_^-^ may be utilized by the Nitrate Reductase Complex (NAR), the first enzyme complex of the denitrification pathway, to promote active growth during combined nitrosative and antibiotic stress.

To elucidate the functional role of this Fhp-NAR metabolic cycling in *P. aeruginosa*, we tested the effects of combined NO and ciprofloxacin treatment on mutants lacking enzymes in this circuit **(Fig. 4E).** We tested this effect with the fluoroquinolone ciprofloxacin due to residual intrinsic aminoglycoside resistance from *P. aeruginosa* mutagenesis procedures [34]. Strains deficient in *nar* and *fhp* are equally susceptible to NO **(Fig. 4E)**. Strains deficient in both enzymes are more sensitive to ciprofloxacin treatment compared to either of the single mutants or WT *P. aeruginosa* (**Fig. 4E**). During combined ciprofloxacin and NO treatment, strains deficient in *fhp* or *nar* fail to recover **(Supp. Fig. 4F-H)**. A *P. aeruginosa* strain lacking all denitrification and detoxification genes (Δ*narGHIJ*-Δ*nirS-*Δ*norCB*-Δ*nosZ*-Δ*fhp*) +*lacZ* is also susceptible to intracellular NO stress and ciprofloxacin treatment; under a combined treatment, this strain also fails to recover **(Supp. Fig. 4I)**. These findings suggest that intracellular NO is shuttled through the detoxification-denitrification circuit to promote growth in the presence of antibiotics in *P. aeruginosa*.

Having determined that NO is metabolically cycled through the simultaneous activity of the detoxification and denitrification pathways, we wanted to determine whether the same metabolic cycle is active in other organisms. First, we tested the efficacy of this metabolic cycle in *P. aeruginosa* PAO1. Like the PA14 strain, *P. aeruginosa* PAO1 is a denitrifying organism that possesses Fhp and a complete denitrification pathway. Therefore, we monitored growth of the strain in the presence of NO, ciprofloxacin, or a combination of both treatments **(Fig. 5B)**. Like *P. aeruginosa* PA14, *P. aeruginosa* PAO1 resists ciprofloxacin when intracellular NO is induced **(Fig. 5B).**

We next wanted to know whether this cycle is intrinsically tied the ability of an organism to denitrify. To test this, we explored the ability for *P. putida* and *A. baumannii* to resist antibiotics in the presence of intracellular NO production. While both *P. putida* KT2440 and *A. baumannii* ATCC 17978 possess an ortholog of Fhp and an assimilatory NAR, they do not encode a dissimilatory NAR complex or complete denitrification pathway [42, 43]. We assessed growth of *P. putida* +*lacZ* and *A. baumannii* +*lacZ* facing intracellular NO stress, in the presence of ciprofloxacin, or a combination of both treatments. Intracellular NO and ciprofloxacin exposure alone inhibit growth of *P. putida* and *A. baumannii*, and neither *P. putida* nor *A. baumannii* recover under the combined exposure **(Fig. 5C-D)**, suggesting that these organisms possess metabolic pathways to detoxify NO that do not allow them to simultaneously resist antibiotic exposure. Collectively, these results support a model where intracellular NO functionally links distinct NO detoxification mechanisms in denitrifying organisms to promote phenotypic antibiotic resistance by maintaining lower membrane potential that limits antibiotic-mediated growth inhibition **(Fig. 6).**

**Figure 6.**
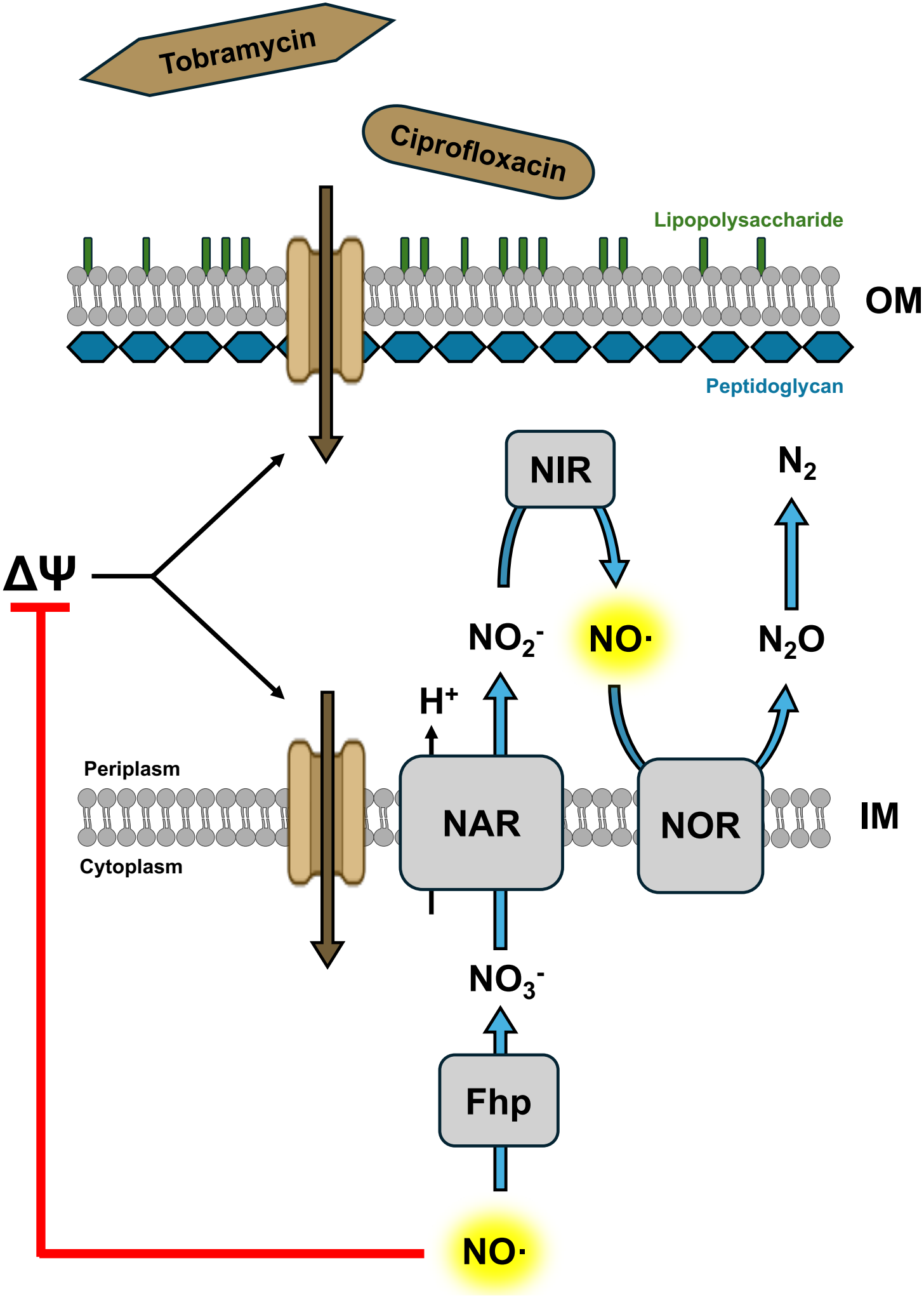
Intracellular NO interacts with both aerobic and anaerobic respiratory pathways, conferring resistance to multiple antibiotics. Model of NO interaction with respiratory pathways in *P. aeruginosa*. Intracellular-derived NO reduces ΔΨ likely by inhibiting aerobic respiration, preventing energy-dependent uptake of aminoglycoside (tobramycin) and fluoroquinolone (ciprofloxacin) antibiotics. NO is oxidized to nitrate (NO_3_^-^) by Fhp; the resulting metabolite is then shuttled into the denitrification pathway, where it may sustain respiration in the face of a reduced ΔΨ. NAR reduces NO_3_^-^ to nitrite (NO_2_^-^), coupled to the translocation of H^+^ across the inner membrane (IM). NO_2_^-^ is reduced to NO by the nitrite reductase complex (NIR). NO can then be reduced by the NOR complex, producing nitrous oxide (N_2_O) and subsequent, non-reactive gases (N_2_) that diffuse across the outer membrane (OM).

## Discussion

NO is a ubiquitous, unstable free radical gas with numerous functions across biological processes. In this study, we developed a method of controlling intracellular NO release within several bacterial species to better understand the consequences of NO production. Utilizing this system, we demonstrate that Fhp and NOR, two known NO detoxification enzymes, have distinct roles in managing intracellular NO in *P. aeruginosa*, and that NO-mediated membrane depolarization and subsequent metabolic cycling of NO and its oxidation products protects the pathogen from certain classes of antibiotics.

Owing to the widespread use of NO across cellular processes, a potential NO metabolic cycle has been described in several microbial and eukaryotic systems [44, 45]. A majority share the common chemical sequence of NO oxidation to NO_3_^-^ via a detoxification enzyme, and then sequential reduction back into NO by a series of nitrate and nitrite reductases [22] that could serve as a respiratory pathway as oxygen becomes limited. By controlling intracellular NO release in organisms with variable denitrification abilities, we probed NO metabolism and its cycling potential depending on intrinsic respiratory versatility. Our work with the denitrifier *P. aeruginosa* revealed a mechanism by which NO-detoxifying pathways coordinate to promote phenotypic drug resistance **(Fig. 4)** that does not occur in non-denitrifying organisms, such as *A. baumannii* **(Fig. 5)**. Our experiments were performed in oxic conditions, which suggests that metabolic cycling of NO into the denitrification pathway can occur alongside aerobic respiration that is particularly important when facing antibiotic stress. Consistent with this, previous reports have illustrated the ability of *P. aeruginosa* to denitrify while aerobically respiring [20, 21]. While our results suggest non-denitrifiers cannot directly resist antibiotic stress through NO metabolic cycling, they often possess Fhp and can respond to NO produced by other cells, including NO produced from denitrification in neighboring cells [46], so metabolic coordination and cycling may occur between heterogeneous microbial communities that pairs denitrifiers and non-denitrifiers to manage NO.

We observed that NOR and Fhp are required for *P. aeruginosa* to counter intracellular NO stress and promote antibiotic resistance in oxic environments **(Fig. 4)**, but examining their unique functional niches allow us to understand the broader mechanisms by which *P. aeruginosa* navigates chemical stressors. Their separate activities may overlap when populations of *P. aeruginosa* encounter differentially oxygenated environments in an infection context and those formed within a biofilm. Indeed, Fhp and NOR are individually required for maintaining biofilm integrity and virulence [47, 48]. A bacterial community may withstand host-induced NO stress by the combined activities of Fhp in oxic areas and NOR in hypoxic areas [49, 50]. Oxygen stratification in biofilms also establishes respiratory transition zones [51], where Fhp and NOR could function simultaneously in the same microenvironment to respond to NO. Having demonstrated that Fhp and NAR bridge the detoxification and denitrification pathways, it is possible that the activity of Fhp can induce activity of NOR working downstream of NAR **(Fig. 6).**

As a known antimicrobial, NO can inactivate terminal cytochrome *c* oxidases, leading to membrane depolarization and growth inhibition [35], which is consistent with our findings **(Fig. 4A).** NO-mediated depolarization can confer tolerance to certain classes of antibiotics and reduces their efficacy [52–54]. In *S.aureus,* bNOS derived intracellular NO contributes to energy conservation and tolerance to vancomycin [55]. In organisms that do not encode bNOS like *P. aeruginosa*, a more common source of intracellular NO is the denitrification pathway. When bacteria rely exclusively on anaerobic respiration, they are more resistant to antibiotics [56, 57]; here, we demonstrate that the presence of intracellular NO is sufficient to promote phenotypic resistance and active growth in the presence of various antibiotic classes. Understanding the connection between NO and this resistance is integral in explaining how NO transitions from a cytotoxic to cytoprotective agent in the context of increased antibiotic resistance, including in *S. aureus* and *P. aeruginosa* that both can produce NO. While we observed intracellular NO promotes resistance to certain antibiotics, the ability to selectively release NO has potential therapeutic benefits; for example, extracellular-derived NO has a synergistic effect with certain classes of antibiotics [58]. Here, we demonstrate a similar result, where releasing intracellular NO yields an additive inhibitory effect with colistin, a polymyxin **(Fig. 4D)**. When paired with our work, these findings suggest NO exposure combined with antibiotics has the potential to improve infection outcomes but requires consideration of the metabolic capabilities of the pathogen and the context where NO will be delivered.

Collectively, this work demonstrates how *P. aeruginosa* coordinates different NO detoxification pathways to metabolize intracellular NO. By developing a controllable intracellular NO delivery system and highlighting its use across microbial species, we revealed how variation in this NO metabolism influences growth in the presence of antibiotics. We hope the broad utility of this approach will define the consequences of NO metabolism in diverse microbes and contexts, ranging from the rhizosphere to bacterial infections.

## Materials and Methods

### Bacterial Strains, Plasmids and Primers

Bacterial strains used are listed in **Table 1**. *Pseudomonas putida* KT2440 was a gift from Benedict Borer [59]. Plasmid vectors utilized are listed in **Table 2**. The pUC18-mini-Tn7T-Gm-lacZ plasmid was a gift from Herbert Schweizer (Addgene plasmid # 63120) [60]. The pFlp-Tc plasmid was a gift from Philip Poole (Addgene plasmid # 222336) [61]. Primers utilized in vector construction and verification are listed in **Table 3**. Experiments involving liquid culture were performed in lysogeny broth (LB) at with aeration at 250 rpm. Experiments with *E. coli, P. aeruginosa* and *A. baumannii* were performed at 37 °C, while those with *P. putida* were performed at 30 °C. When necessary, antibiotics were used at the following concentrations unless otherwise indicated: 20 μg/mL gentamicin, 10 μg/mL chloramphenicol.

**Table 1:** Bacterial Strains.

| **Strain** | **Description/Genotype** | **Source** |
|---|---|---|
| ***Escherichia coli*** |  |  |
| DH5α | *E. coli* cloning strain for vector construction | Lab collection |
| DH5α +p*lacZ* | Harbors lacZ_pUC18 | This study |
| SM10 | *E. coli* cloning strain for conjugation | Lab collection |
| ***Pseudomonas aeruginosa*** |  |  |
| UCBPP PA14 (PA14) | WT laboratory *P. aeruginosa* strain | Lab collection |
| PAO1 | WT laboratory *P. aeruginosa* strain | Lab collection |
| PA14 Δ*fhp* | In-frame deletion of *fhp* (*PA14_29640*) | Lab collection |
| PA14 Δ*norCB* | In-frame deletion of *norCB* (*PA14_06810*, *PA14_06830)* | Lab collection |
| PA14 *Δfhp* Δ*norCB* | In-frame deletion of *fhp* and *norCB* | Lab collection |
| PA14 Δ*narGHIJ* | In-frame deletion of *narGHIJ (PA14_13780-13830)* | Lab collection |
| PA14 Δ*narGHIJ* Δ*fhp* | In-frame deletion of *narGHIJ* and *fhp* | This study |
| PA14 Δ*narGHIJ* Δ*nirS* Δ*norCB* Δ*nosZ* Δ*fhp* | In-frame deletion of *narGHIJ, nirS (PA14_06750), norCB, nosZ (PA14_20200),* and *fhp* | Lab collection |
| PA14 +*lacZ* | PA14 *att*Tn7*:: rhaSR-PrhaBAD-lacZ-gm-frt* | This study |
| PAO1 +*lacZ* | PAO1 *att*Tn7*:: rhaSR-PrhaBAD-lacZ-gm-frt* | This study |
| PA14 Δ*fhp* +*lacZ* | Δ*fhp att*Tn7*:: rhaSR-PrhaBAD-lacZ-gm-frt* | This study |
| PA14 Δ*norCB* +*lacZ* | Δ*norCB att*Tn7*:: rhaSR-PrhaBAD-lacZ-gm-frt* | This study |
| PA14 Δ*fhp ΔnorCB* +*lacZ* | Δ*fhp* Δ*norCB att*Tn7*:: rhaSR-PrhaBAD-lacZ-gm-frt* | This study |
| PA14 Δ*narGHIJ* +*lacZ* | Δ*narGHIJ att*Tn7*:: rhaSR-PrhaBAD-lacZ-gm-frt* | This study |
| PA14 Δ*narGHIJ* Δ*fhp* +*lacZ* | Δ*narGHIJ* Δ*fhp att*Tn7*:: rhaSR-PrhaBAD-lacZ-gm-frt* | This study |
| PA14 Δ*narGHIJ* Δ*nirS* Δ*norCB* Δ*nosZ* Δ*fhp* +*lacZ* | Δ*narGHIJ* Δ*nirS* Δ*norCB* Δ*nosZ* Δ*fhp att*Tn7*:: rhaSR-PrhaBAD-lacZ-gm-frt* | This study |
| PA14 +*lacZ* GentS | PA14 *att*Tn7*:: rhaSR-PrhaBAD-lacZ* | This study |
| PA14 Δ*fhp* +*lacZ* GentS | Δ*fhp att*Tn7*:: rhaSR-PrhaBAD-lacZ* | This study |
| PA14 Δ*fhp* Δ*norCB* +*lacZ* GentS | Δ*fhp* Δ*norCB att*Tn7*:: rhaSR-PrhaBAD-lacZ* | This study |
| PA14 Δ*norCB* +*lacZ* GentS | Δ*norCB att*Tn7*:: rhaSR-PrhaBAD-lacZ* | This study |
| PA14 Δ*fhp* +*lacZ* GentS + pFhp | Δ*fhp att*Tn7*:: rhaSR-PrhaBAD-lacZ;* Harbors *fhp*_pMQ72 | This study |
| PA14 Δ*norCB* +lacZ GentS + pNOR | Δ*norCB att*Tn7*:: rhaSR-PrhaBAD-lacZ;* Harbors norCBD_pMQ72 | This study |
| PA14 Δ*fhp* +*lacZ* GentS + pNOR | Δ*fhp att*Tn7*:: rhaSR-PrhaBAD-lacZ;* Harbors norCBD_pMQ72 | This study |
| PA14 Δ*norCB* +lacZ GentS + pFhp | Δ*norCB att*Tn7*:: rhaSR-PrhaBAD-lacZ;* Harbors *fhp*_pMQ72 | This study |
| ***Pseudomonas putida*** |  |  |
| KT2440 | WT laboratory *P. putida* strain | [59] |
| KT2440 +*lacZ* | *att*Tn7*:: rhaSR-PrhaBAD-lacZ-gm-frt* | This study |
| ***Acinetobacter baumannii*** |  |  |
| ATCC 17978 | WT laboratory *A. baumannii* strain | Lab collection |
| ATCC 17978 +*lacZ* | *att*Tn7*:: rhaSR-PrhaBAD-lacZ-gm-frt* | This study |

**Table 2:** Plasmid vectors.

| **Plasmid** | **Description** | **Source** |
|---|---|---|
| lacZ_pUC18 | pUC18-mini-Tn7T-Gm-lacZ | [60] |
| pTNS1 | Plasmid vector harboring Tn7 transposase | Lab collection |
| pJM220 | Plasmid vector for *att*Tn7 integration of rhamnose-inducible expression system (rhaSR-PrhaBAD) | Lab collection, [26] |
| fhp_pMQ30 | Plasmid vector for allelic exchange of *fhp* in *P. aeruginosa* UCBPP PA14 | Lab collection. [34] |
| pMQ72 | Plasmid vector for arabinose-inducible expression system (araC-ParaBAD) | Lab collection, [34] |
| *fhp*_pMQ72 | Harbors *fhp* under arabinose inducible promoter in pMQ72 vector | This study |
| *norCBD*_pMQ72 | Harbors *norCBD* under arabinose inducible promoter in pMQ72 vector | This study |
| pFlp-Tc | Plasmid vector harboring Flp recombinase | [61] |

**Table 3:**
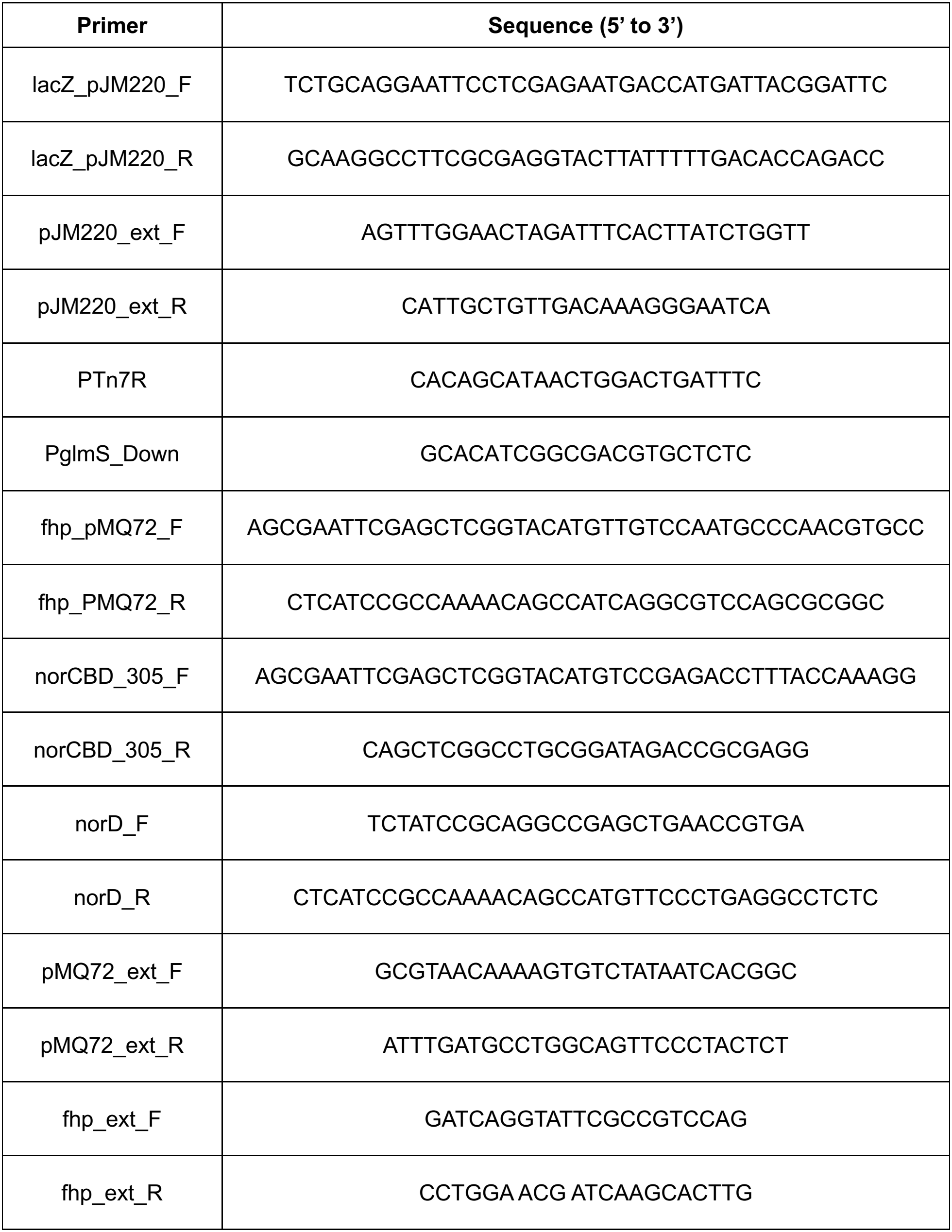
Primers.

### Construction of inducible *lacZ* strains

To control expression of β-galactosidase, *lacZ* was placed under L-rhamnose (CAS# 10030-85-0) inducible control utilizing the pJM220 vector. The *lacZ* gene was amplified by polymerase chain reaction (PCR) from pUC18-mini-Tn7T-Gm-*lacZ* utilizing the lacZ_pJM220_F and lacZ_pJM220_R primers. A restriction digest was performed on the pJM220 vector with *Hind*III and *Kpn*I restriction sites.

PCR and restriction digest cleanups were performed using Monarch® Spin PCR & DNA Cleanup Kit (NEB #T1135). Vector and insert were ligated using Gibson Assembly. Constructs were transformed into chemically competent *E. coli* DH5α and plasmids were extracted by Monarch® Spin Plasmid Miniprep Kit (NEB #T1110L). Purified plasmids were verified for correct gene insertion by colony PCR. Insertion of *lacZ* in pJM220 was verified by pJM220_ext_F and pJM220_ext_R primers. Sequence integrity was confirmed by sequencing; plasmid vectors were then transformed into chemically competent *E. coli* SM10.

Triparental conjugation for chromosomal integration of the *lacZ* pJM220 construct was performed according to Choi & Schweizer [62]. Chloramphenicol and gentamicin selection was used to select for *P. aeruginosa* strains harboring the integrated construct. Integration was confirmed by colony PCR with PTn7R and Pglms_Down primers. The rhamnose-inducible *lacZ* was integrated into WT PA14, Δ*fhp,* Δ*norCB,* Δ*fhp* Δ*norCB,* Δ*narGHIJ,* Δ*narGHIJ* Δ*fhp*, and Δ*narGHIJ* Δ*nirS* Δ*norCB* Δ*nos* Δ*fhp* strains. The construct was integrated into *P. aeruginosa* strain PAO1 and *A. baumannii* ATCC 17978, for which chloramphenicol and gentamicin selection was also used. The construct was also integrated into *P. putida* KT2440, for which selection for the construct was accomplished using Vogel-Bonner minimal medium (VBMM) and gentamicin.

### Flp-mediated excision of gentamicin resistance cassette

The allow for gentamicin mediated selection of the pMQ72 complementation strains, the gentamicin resistance cassette of strains integrated with the pJM220 was removed by Flp mediated recombination, performed according to Jorrin et al [61]. *E. coli* SM10 harboring pFlp-Tc was conjugated with PA14 +*lacZ*, Δ*fhp* +*lacZ* and Δ*norCB* +*lacZ*. Gentamicin sensitivity was confirmed phenotypically by streaking cells on gentamicin LB agar plates, which yielded no growth.

### Construction of complement strains

To complement the Δ*fhp* and Δ*norCB* mutant strains, the genes were placed under arabinose inducible control utilizing the pMQ72 vector. The *fhp* gene was amplified from a WT PA14 colony utilizing the fhp_pMQ72_F and fhp_PMQ72_R primers. The *norCBD* operon was amplified in two parts; *norCB* and the first 305 base pairs of *norD* were amplified from a WT PA14 colony utilizing norCBD_305_F and norCBD_305_R primers. The remaining portion of *norD* was amplified with norD_F and norD_R primers. A restriction digest was performed on the pMQ72 vector with *Hind*III and *Kpn*I restriction sites. PCR and restriction digest cleanups were performed as described previously. Insertion of *fhp* and *norCBD* were verified by pMQ72_ext_F and pMQ72_ext_R primers. Sequence integrity was confirmed by sequencing; plasmid vectors were then transformed into chemically competent *E. coli* SM10.

The Δ*fhp* +*lacZ* GentS and Δ*norCB* +*lacZ* GentS strains were complemented with fhp_pMQ72 and norCBD_pMQ72, respectively, by conjugation. The strains were also “inversely complemented” by conjugating Δ*fhp* +*lacZ* GentS with norCBD_pMQ72 and Δ*norCB* +*lacZ* GentS with fhp_pMQ72.

### Construction of Δ*narGHIJ* Δ*fhp* strain

The Δ*narGHIJ* Δ*fhp* double mutant was created following the protocol of Hmelo et al. [63], utilizing two-step allelic exchange with the pMQ30 vector background [34]. The fhp_pMQ30 plasmid was used to delete *fhp* in a Δ*narGHIJ* background. Deletion was confirmed by colony PCR using fhp_ext_F and fhp_ext_R primers.

### β-galactosidase activity assay

β-galactosidase activity was measured as described by Miller [27]. PA14 +*lacZ* cells were grown to mid-log phase (OD_500_ ∼ 0.5). Cells were lysed by adding 500 µL cell culture, 500 µL Z-buffer (0.06 M Na_2_HPO_4_, 0.04 M NaH_2_PO_4_, 0.01 M KCl, 0.001 M MgSO_4_, 0.05 M β-mercaptoethanol), 100 µl chloroform and 50 µl 0.1% SDS. Mixtures were vortexed for 10 seconds and allowed to rest at room temperature for 10 min. 200 µL of 4 mg/mL *o*-Nitrophenyl-β-D-galactopyranoside (ONPG) (ChemScene CS-3045) in phosphate buffer (0.06 M Na_2_HPO_4_, 0.04 M NaH_2_PO_4_) was added to initiate the reaction. Once a sufficient yellow color was achieved, the reaction was terminated by addition of 0.5 mL of 1 M Na_2_CO_3_. A_420_ was measured to quantify *o-*nitrophenol formation. Units of activity (Miller Units) were calculated using Equation 1,

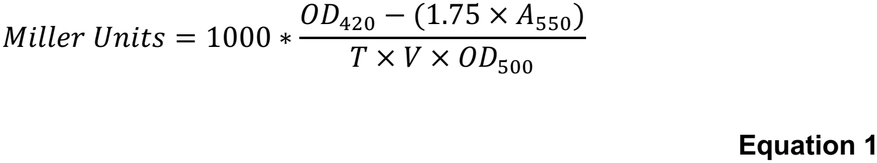

where T is the time between addition of ONPG and development of sufficient yellow color and V is the volume of culture used.

### Griess assay

Cells were grown overnight with no rhamnose, 0.5 mM and 1 mM rhamnose conditions at 37°C with and without 1 mM β-gal-NONOate (CAS# 357192-77-9, Cayman Chemical). 1 mL of cells were pelleted and 100 μL of supernatant was added to a 96-well plate, to which 50 μL of Griess reagent (44 mM sulphanilamide (CAS# 3-74-1, ChemCruz), 2 mM N-(1-naphthyl) ethylenediamine dihydrochloride (CAS# 1465-25-4, ChemCruz) in 2.5% v/v H₃PO₄) and 100 μL of 25 mM VCl_3_ (1 M HCl) was added. Solutions were incubated at 37 °C for 20 minutes and A_540_ was measured to quantify total nitrate and nitrite levels.

To determine total nitrite levels, 100 μL of supernatant was added to a 96-well plate, to which 50 μL of Griess reagent and 100 μL of 1 M HCl was added. Solutions were incubated at room temperature for 20 minutes and A_540_ was measured to quantify total nitrite levels. Nitrate and nitrite standard curves were created from 1 mM NaNO_3_ and 1 mM NaNO_2_ solutions. Nitrate levels were determined by subtracting total nitrite concentrations from total nitrate and nitrite concentrations.

### Growth curves of rhamnose-inducible β-galactosidase strains

Cells were grown overnight at 37°C. Cells were normalized to OD_500_ (for *P. aeruginosa* PA14) or OD_600_ of 0.05. 10 µL of normalized cell culture was grown in a 96-well plate with 150 µL LB supplemented with varying concentrations of rhamnose and 1 mM β-gal-NONOate. When necessary to sustain the *fhp_pMQ72* and *norCBD_pMQ72* plasmids, gentamicin sulfate (CAS# 1405-41-0, VWR) was added to a final concentration of 1 μg/mL.

To examine antibiotic tolerance, antibiotics were added to final concentration of 1 μg/mL for tobramycin (CAS# 32986-56-4, ThermoScientific), 0.02 μg/mL for ciprofloxacin (CAS# 85721-33-1, Tokyo Chemical Industry), and 0.3 μg/mL for colistin sulfate (CAS# 1264-72-8, Toronto Research Chemicals).

Cells were grown, shaking, at 37°C for 24hrs. OD_500_ (for *P. aeruginosa* PA14) or OD_600_ was measured every 30 min to track growth of culture.

### Membrane potential (ΔΨ) measurement

Bacterial membrane potential was measured as described by Hudson et al [64]. From an overnight culture, cells were diluted to OD_500_ – 0.1 in 4 mL of LB. Tobramycin, rhamnose and β-gal-NONOate were added to appropriate concentrations. Cultures were incubated at 37°C until mid-exponential phase (OD_500_ ∼ 0.5) was reached. Cultures were normalized to OD_500_ of 1 in 900 µL of PBS in 1 mL Eppendorf tubes. Ethylenediaminetetraacetic acid (EDTA) was added to a final concentration of 10 mM; cultures were treated with EDTA at room temperature for 5 min. After treatment, cells were spun at 2,400 RCF for 10 minutes to remove EDTA. EDTA-treated cells were resuspended in 1 mL of assay buffer (130 mM NaCl, 60 mM Na_2_HPO_4_, 60 mM NaH_2_PO_4_, 10 mM glucose, 5 mM KCl, and 0.5 mM MgCl_2_, pH 7). DiOC_2_(3) (Item No. 39456, Cayman Chemical) was added to samples for a final concentration of 30 µM. 200 µL of the DiOC_2_(3) treated cells to opaque 96-well plates. CCCP (CAS# 555-60-2, Thermofisher Scientific), when necessary, was added to a final concentration of 5 µM.

As DiOC_2_(3) accumulated intracellularly, the emission wavelength shifts from 530nm (green) to 670nm (red) [37]. After incubating plates for 5 min at room temperature, DiOC_2_(3) accumulation was read with an excitation wavelength of 450 nm and emission wavelength of 530 nm and 670 nm. Red/Green ratios were calculated to approximate membrane potential; a higher ratio is indicative of a relatively hyperpolarized membrane.

## Acknowledgements

We thank members of the Lonergan laboratory for feedback and Benedict Borer for *Pseudomonas putida* strain KT2440. This work was supported in part by National Institutes of Health (NIH) Grant K22AI182146 to Z.R.L.

## Notes

### Competing Interest Statement

The authors have declared no competing interest.

## References

1. Wang, Y. and E.G. Ruby, The roles of NO in microbial symbioses. Cell Microbiol, 2011. 13(4): p. 518–26.

2. Gusarov, I., et al., Bacterial nitric-oxide synthases operate without a dedicated redox partner. J Biol Chem, 2008. 283(19): p. 13140–7.

3. Kuypers, M.M.M., H.K. Marchant, and B. Kartal, The microbial nitrogen-cycling network. Nature Reviews Microbiology, 2018. 16(5): p. 263–276.

4. Foweraker, J.E., et al., Phenotypic variability of Pseudomonas aeruginosa in sputa from patients with acute infective exacerbation of cystic fibrosis and its impact on the validity of antimicrobial susceptibility testing. J Antimicrob Chemother, 2005. 55(6): p. 921–7.

5. Qin, S., et al., Pseudomonas aeruginosa: pathogenesis, virulence factors, antibiotic resistance, interaction with host, technology advances and emerging therapeutics. Signal Transduction and Targeted Therapy, 2022. 7(1): p. 199.

6. Spero, M.A. and D.K. Newman, Chlorate Specifically Targets Oxidant-Starved, Antibiotic-Tolerant Populations of Pseudomonas aeruginosa Biofilms. mBio, 2018. 9(5): p. 10.1128/mbio.01400-18.

7. André, A.C., M. Laborde, and B.S. Marteyn, The battle for oxygen during bacterial and fungal infections. Trends Microbiol, 2022. 30(7): p. 643–653.

8. Kolpen, M., et al., Nitrous oxide production in sputum from cystic fibrosis patients with chronic Pseudomonas aeruginosa lung infection. PLoS One, 2014. 9(1): p. e84353.

9. Carlson, C.A. and J.L. Ingraham, Comparison of denitrification by Pseudomonas stutzeri, Pseudomonas aeruginosa, and Paracoccus denitrificans. Applied and Environmental Microbiology, 1983. 45(4): p. 1247–1253.

10. Cole, J.A., Anaerobic bacterial response to nitric oxide stress: Widespread misconceptions and physiologically relevant responses. Molecular Microbiology, 2021. 116(1): p. 29–40.

11. Wilbert, S.A. and D.K. Newman, The contrasting roles of nitric oxide drive microbial community organization as a function of oxygen presence. Current Biology, 2022. 32(24): p. 5221–5234.e4.

12. Wang, R.Z., et al., Widespread detoxifying NO reductases impart a distinct isotopic fingerprint on N2O under anoxia. Proceedings of the National Academy of Sciences, 2024. 121(25): p. e2319960121.

13. Darling, K.E. and T.J. Evans, Effects of nitric oxide on Pseudomonas aeruginosa infection of epithelial cells from a human respiratory cell line derived from a patient with cystic fibrosis. Infect Immun, 2003. 71(5): p. 2341–9.

14. Kim, J.H., et al., Targeting Anaerobic Respiration in Pseudomonas aeruginosa with Chlorate Improves Healing of Chronic Wounds. Advances in Wound Care, 2024. 13(2): p. 53–69.

15. Arai, H., et al., Transcriptional Regulation of the Flavohemoglobin Gene for Aerobic Nitric Oxide Detoxification by the Second Nitric Oxide-Responsive Regulator of Pseudomonas aeruginosa. Journal of Bacteriology, 2005. 187(12): p. 3960–3968.

16. Bang, I.-S., et al., Maintenance of Nitric Oxide and Redox Homeostasis by the Salmonella Flavohemoglobin Hmp *. Journal of Biological Chemistry, 2006. 281(38): p. 28039–28047.

17. Richardson, A.R., P.M. Dunman, and F.C. Fang, The nitrosative stress response of Staphylococcus aureus is required for resistance to innate immunity. Molecular Microbiology, 2006. 61(4): p. 927–939.

18. Poole, R.K. and M.N. Hughes, New functions for the ancient globin family: bacterial responses to nitric oxide and nitrosative stress. Molecular Microbiology, 2000. 36(4): p. 775–783.

19. Arai, H., T. Kodama, and Y. Igarashi, Effect of nitrogen oxides on expression of the nir and nor genes for denitrification in Pseudomonas aeruginosa. FEMS Microbiol Lett, 1999. 170(1): p. 19–24.

20. Chen, F., Q. Xia, and L.K. Ju, Aerobic denitrification of Pseudomonas aeruginosa monitored by online NAD(P)H fluorescence. Appl Environ Microbiol, 2003. 69(11): p. 6715–22.

21. Chen, F., Q. Xia, and L.K. Ju, Competition between oxygen and nitrate respirations in continuous culture of Pseudomonas aeruginosa performing aerobic denitrification. Biotechnol Bioeng, 2006. 93(6): p. 1069–78.

22. Robinson, J.L., et al., An integrated network analysis reveals that nitric oxide reductase prevents metabolic cycling of nitric oxide by Pseudomonas aeruginosa. Metab Eng, 2017. 41: p. 67–81.

23. Lundberg, J.O. and E. Weitzberg, Nitric oxide signaling in health and disease. Cell, 2022. 185(16): p. 2853–2878.

24. Yang, T., A.N. Zelikin, and R. Chandrawati, Progress and Promise of Nitric Oxide-Releasing Platforms. Adv Sci (Weinh), 2018. 5(6): p. 1701043.

25. Chen, C., et al., Delivery of nitric oxide released from beta-Gal-NONOate activation by beta-galactosidase and its activity against Escherichia coli. Biol Pharm Bull, 2006. 29(6): p. 1239–41.

26. Meisner, J. and J.B. Goldberg, The Escherichia coli rhaSR-PrhaBAD Inducible Promoter System Allows Tightly Controlled Gene Expression over a Wide Range in Pseudomonas aeruginosa. Applied and Environmental Microbiology, 2016. 82(22): p. 6715–6727.

27. Miller, J., Experiments in Molecular Genetics. 1972: Cold Spring Harbor Laboratory.

28. Sharma, V., C.E. Noriega, and J.J. Rowe, Involvement of NarK1 and NarK2 Proteins in Transport of Nitrate and Nitrite in the Denitrifying Bacterium Pseudomonas aeruginosa PAO1. Applied and Environmental Microbiology, 2006. 72(1): p. 695–701.

29. Grace, A., et al., Pseudomonas aeruginosa reference strains PAO1 and PA14: A genomic, phenotypic, and therapeutic review. Front Microbiol, 2022. 13: p. 1023523.

30. Belda, E., et al., The revisited genome of Pseudomonas putida KT2440 enlightens its value as a robust metabolic chassis. Environmental Microbiology, 2016. 18(10): p. 3403–3424.

31. Gardner, P.R., et al., Nitric oxide dioxygenase: an enzymic function for flavohemoglobin. Proc Natl Acad Sci U S A, 1998. 95(18): p. 10378–83.

32. Zhou, G., et al., Functional roles of norCB in Pseudomonas aeruginosa ATCC 9027 under aerobic conditions. J Basic Microbiol, 2019. 59(11): p. 1154–1162.

33. Toyofuku, M. and S.S. Yoon, Nitric Oxide, an Old Molecule With Noble Functions in Pseudomonas aeruginosa Biology. Adv Microb Physiol, 2018. 72: p. 117–145.

34. Shanks, R.M.Q., et al., Saccharomyces cerevisiae-Based Molecular Tool Kit for Manipulation of Genes from Gram-Negative Bacteria. Applied and Environmental Microbiology, 2006. 72(7): p. 5027–5036.

35. Borisov, V.B., et al., Interaction of the bacterial terminal oxidase cytochrome bd with nitric oxide. FEBS Letters, 2004. 576(1-2): p. 201–204.

36. Hudson, M.A., D.A. Siegele, and S.W. Lockless, Use of a Fluorescence-Based Assay To Measure Escherichia coli Membrane Potential Changes in High Throughput. Antimicrob Agents Chemother, 2020. 64(9).

37. Horak, R.D., J.A. Ciemniecki, and D.K. Newman, Bioenergetic suppression by redox-active metabolites promotes antibiotic tolerance in Pseudomonas aeruginosa. Proceedings of the National Academy of Sciences, 2024. 121(46): p. e2406555121.

38. Taber, H.W., et al., Bacterial uptake of aminoglycoside antibiotics. Microbiol Rev, 1987. 51(4): p. 439–57.

39. Corona, F. and J.L. Martinez, Phenotypic Resistance to Antibiotics. Antibiotics (Basel), 2013. 2(2): p. 237–55.

40. Shariati, A., et al., The resistance mechanisms of bacteria against ciprofloxacin and new approaches for enhancing the efficacy of this antibiotic. Front Public Health, 2022. 10: p. 1025633.

41. Andrade, F.F., et al., Colistin Update on Its Mechanism of Action and Resistance, Present and Future Challenges. Microorganisms, 2020. 8(11).

42. Sparacino-Watkins, C., J.F. Stolz, and P. Basu, Nitrate and periplasmic nitrate reductases. Chemical society reviews, 2013. 43(2): p. 676–706.

43. Nie, L., et al., Cyclic di-GMP inhibits nitrate assimilation by impairing the antitermination function of NasT in Pseudomonas putida. Nucleic Acids Research, 2024. 52(1): p. 186–203.

44. Platzen, L., et al., Role of flavohaemoprotein Hmp and nitrate reductase NarGHJI of Corynebacterium glutamicum for coping with nitrite and nitrosative stress. FEMS Microbiology Letters, 2014. 350(2): p. 239–248.

45. Reutov, V.P. and E.G. Sorokina, NO-synthase and nitrite-reductase components of nitric oxide cycle. Biochemistry (Moscow), 1998. 63(7): p. 874–884.

46. Medinets, S., et al., A review of soil NO transformation: Associated processes and possible physiological significance on organisms. Soil Biology and Biochemistry, 2015. 80: p. 92–117.

47. Gao, L., et al., Reduction of PCN biosynthesis by NO in Pseudomonas aeruginosa. Redox Biology, 2016. 8: p. 252–258.

48. Zhu, X., et al., Nitric Oxide-Mediated Induction of Dispersal in Pseudomonas aeruginosa Biofilms Is Inhibited by Flavohemoglobin Production and Is Enhanced by Imidazole. Antimicrob Agents Chemother, 2018. 62(3).

49. Coluccio, A., F. Lopez Palomera, and M.A. Spero, Anaerobic bacteria in chronic wounds: Roles in disease, infection and treatment failure. Wound Repair Regen, 2024. 32(6): p. 840–857.

50. Davis, Kimberly M., S. Mohammadi, and Ralph R. Isberg, Community Behavior and Spatial Regulation within a Bacterial Microcolony in Deep Tissue Sites Serves to Protect against Host Attack. Cell Host & Microbe, 2015. 17(1): p. 21–31.

51. Livingston, J., et al., Visualization of mRNA Expression in Pseudomonas aeruginosa Aggregates Reveals Spatial Patterns of Fermentative and Denitrifying Metabolism. Applied and Environmental Microbiology, 2022. 88(11): p. e00439–22.

52. Gusarov, I., et al., Endogenous nitric oxide protects bacteria against a wide spectrum of antibiotics. Science, 2009. 325(5946): p. 1380–4.

53. McCollister, B.D., et al., Nitric oxide protects bacteria from aminoglycosides by blocking the energy-dependent phases of drug uptake. Antimicrob Agents Chemother, 2011. 55(5): p. 2189–96.

54. Webster, C.M. and M. Shepherd, The nitric oxide paradox: antimicrobial and inhibitor of antibiotic efficacy. Emerg Top Life Sci, 2024. 8(1): p. 37–43.

55. Kinkel, T.L., et al., An essential role for bacterial nitric oxide synthase in Staphylococcus aureus electron transfer and colonization. Nat Microbiol, 2016. 2: p. 16224.

56. Gentry-Lear, Z., C. Lopez Padilla, and M.A. Spero, Hijacking anaerobic metabolism to restore antibiotic efficacy in Pseudomonas aeruginosa. Appl Environ Microbiol, 2025. 91(10): p. e0142525.

57. Sun, M., et al., Dynamic interplay between microbial denitrification and antibiotic resistance under enhanced anoxic denitrification condition in soil. Environmental Pollution, 2017. 222: p. 583–591.

58. Rouillard, K.R., et al., Exogenous Nitric Oxide Improves Antibiotic Susceptibility in Resistant Bacteria. ACS Infect Dis, 2021. 7(1): p. 23–33.

59. Borer, B., H. Kleyer, and D. Or, Primary carbon sources and self-induced metabolic landscapes shape community structure in soil bacterial hotspots. Soil Biology and Biochemistry, 2022. 168: p. 108620.

60. Choi, K.H., et al., A Tn7-based broad-range bacterial cloning and expression system. Nat Methods, 2005. 2(6): p. 443–8.

61. Jorrin, B., et al., Stable, fluorescent markers for tracking synthetic communities and assembly dynamics. Microbiome, 2024. 12(1): p. 81.

62. Choi, K.-H. and H.P. Schweizer, mini-Tn7 insertion in bacteria with single attTn7 sites: example Pseudomonas aeruginosa. Nature Protocols, 2006. 1(1): p. 153–161.

63. Hmelo, L.R., et al., Precision-engineering the Pseudomonas aeruginosa genome with two-step allelic exchange. Nature Protocols, 2015. 10(11): p. 1820–1841.

64. Hudson, M.A., A. Siegele Deborah, and W. Lockless Steve, Use of a Fluorescence-Based Assay To Measure Escherichia coli Membrane Potential Changes in High Throughput. Antimicrobial Agents and Chemotherapy, 2020. 64(9): p. 10.1128/aac.00910-20.

