## Supplemental_Info for "Metabolic cycling of intracellular nitric oxide promotes phenotypic drug resistance in *Pseudomonas aeruginosa*"

*Correspondence: z.lonergan@rutgers.edu

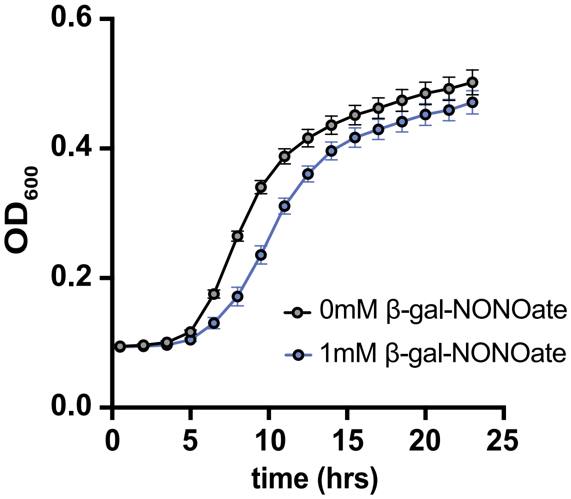


**Supplemental Figure 1. β-gal-NONOate derived NO inhibits growth of *E. coli* harboring plasmid-based *lacZ*.** Growth monitored by absorbance at 600 nm of *E. coli* DH5α +p*lacZ* in LB, supplemented with 1mM β-gal-NONOate. n = 3 biological replicates, mean +/- S.E.M

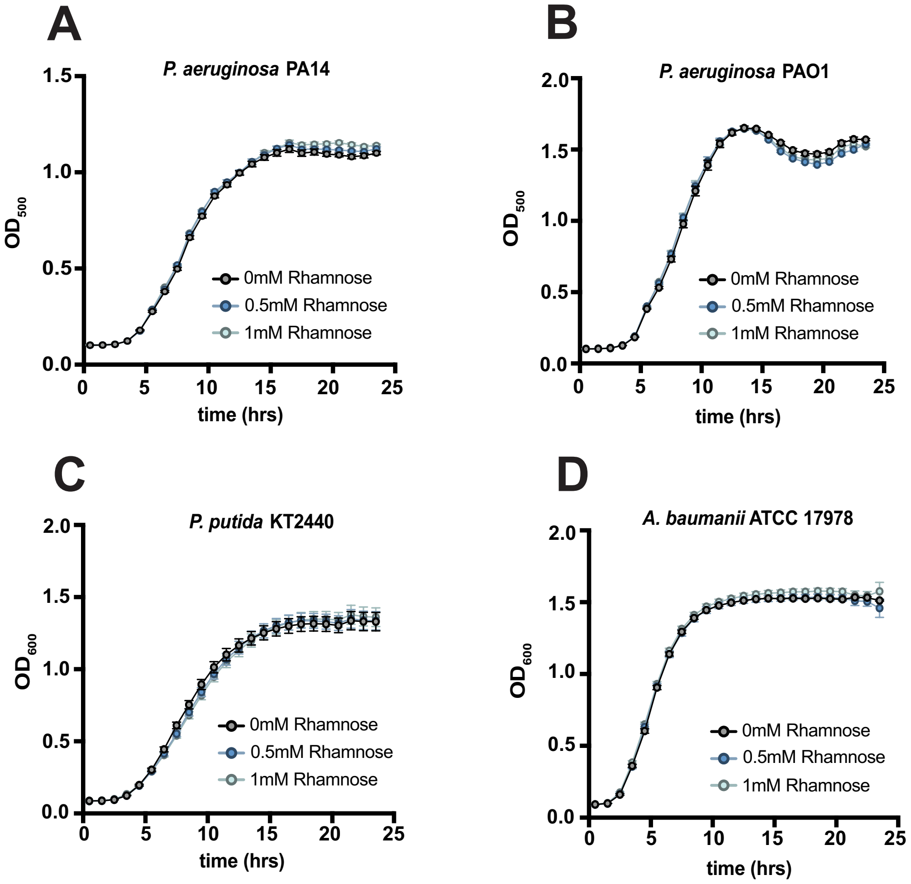


**Supplemental Figure 2. Rhamnose does not alter growth of multiple bacterial species. (A)** Growth monitored by absorbance at 500 nm of PA14 +*lacZ* in LB, supplemented with 0mM, 0.5mM and 1mM L-rhamnose. n = 3 biological replicates, mean +/- S.E.M. **(B)** Growth monitored by absorbance at 500 nm of PAO1 +*lacZ* in LB, supplemented with 0mM, 0.5mM and 1mM L-rhamnose. n = 3 biological replicates, mean +/- S.E.M. **(C)** Growth monitored by absorbance at 500 nm of *P. putida* +*lacZ* in LB, supplemented with 0mM, 0.5mM and 1mM L-rhamnose. n = 3 biological replicates, mean +/- S.E.M. **(D)** Growth monitored by absorbance at 500 nm of *A. baumannii* +*lacZ* in LB, supplemented with 0mM, 0.5 mM and 1 mM L-rhamnose. n = 3 biological replicates, mean +/- S.E.M.

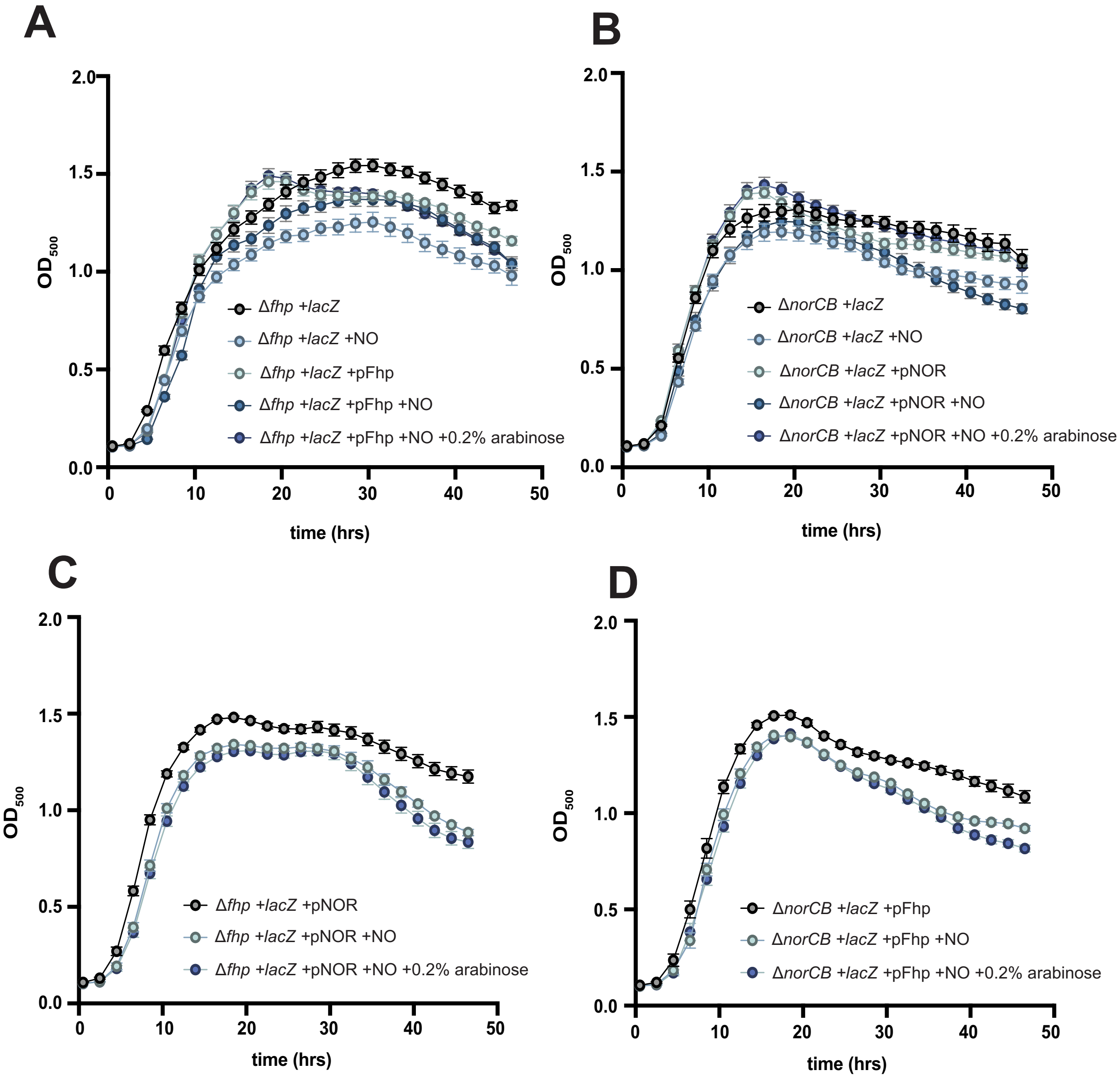


**Supplemental Figure 3. Fhp and NOR possess distinct roles in endogenous NO detoxification over different growth stages (A)** Growth monitored by absorbance at 500 nm of Δ*fhp* +*lacZ* complemented with $P_{araBAD}$-*fhp.* Strains were treated with 0.5mM L-rhamnose and 1mM β-gal-NONOate (NO), 0.2% arabinose, or a combination of both treatments. n = 3 biological replicates, mean +/- S.E.M. **(B)** Growth monitored by absorbance at 500 nm of Δ*norCB* +*lacZ* complemented with $P_{araBAD}$-*norCBD.* Strains were treated with 0.5mM L-rhamnose and 1mM β-gal-NONOate (NO), 0.2% arabinose, or a combination of both treatments. n = 3 biological replicates, mean +/- S.E.M. **(C)** Growth monitored by absorbance at 500 nm of Δ*fhp* +*lacZ* complemented with $P_{araBAD}$-*norCBD.* Strains were treated with 0.5mM L-rhamnose and 1mM β-gal-NONOate (NO), 0.2% arabinose, or a combination of both treatments. n = 3 biological replicates, mean +/- S.E.M. **(D)** Growth monitored by absorbance at 500 nm of Δ*norCB* +*lacZ* complemented with $P_{araBAD}$-*fhp.* Strains were treated with 0.5mM L-rhamnose and 1mM β-gal-NONOate (NO), 0.2% arabinose, or a combination of both treatments. n = 3 biological replicates, mean +/- S.E.M.

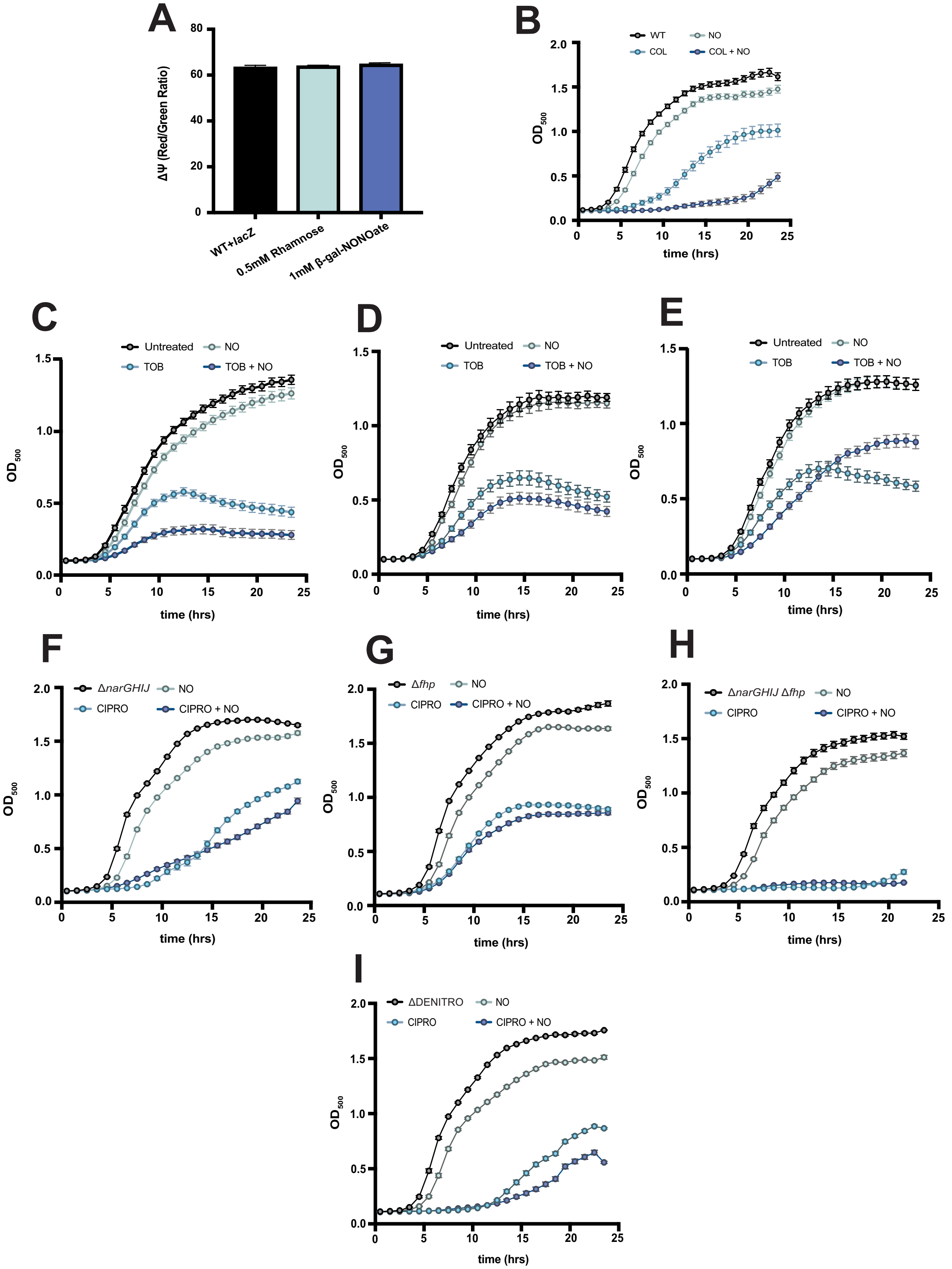

A
ΔΨ (Red/Green Ratio)
0 20 40 60 80
WT+*lacZ*
0.5mM Rhamnose
1mM β-gal-NONOate

B
WT
NO
COL
COL + NO
$OD_{500}$
0.0 0.5 1.0 1.5 2.0
0 5 10 15 20 25
time (hrs)

C
Untreated
NO
TOB
TOB + NO
$OD_{500}$
0.0 0.5 1.0 1.5
0 5 10 15 20 25
time (hrs)

D
Untreated
NO
TOB
TOB + NO
$OD_{500}$
0.0 0.5 1.0 1.5
0 5 10 15 20 25
time (hrs)

E
Untreated
NO
TOB
TOB + NO
$OD_{500}$
0.0 0.5 1.0 1.5
0 5 10 15 20 25
time (hrs)

F
Δ*narGHIJ*
NO
CIPRO
CIPRO + NO
$OD_{500}$
0.0 0.5 1.0 1.5 2.0
0 5 10 15 20 25
time (hrs)

G
Δ*fhp*
NO
CIPRO
CIPRO + NO
$OD_{500}$
0.0 0.5 1.0 1.5 2.0
0 5 10 15 20 25
time (hrs)

H
Δ*narGHIJ* Δ*fhp*
NO
CIPRO
CIPRO + NO
$OD_{500}$
0.0 0.5 1.0 1.5 2.0
0 5 10 15 20 25
time (hrs)

I
ΔDENITRO
NO
CIPRO
CIPRO + NO
$OD_{500}$
0.0 0.5 1.0 1.5 2.0
0 5 10 15 20 25
time (hrs)

**Supplemental Figure 4. The NO detoxification and denitrification pathways work in tandem to confer antibiotic resistance in the face of membrane depolarization (A)** Membrane potential ($\Delta\Psi$), reported as the red/green ratio of $DiOC_2(3)$, of WT *P. aeruginosa* strain PA14 +*lacZ* GentS in LB, or supplemented with 0.5 mM L-rhamnose alone, or 1 mM β-gal-NONOate alone. n = 3 biological replicates, mean +/- S.E.M. **(B)** Growth monitored by absorbance at 500 nm of PA14 +*lacZ* GentS in LB, supplemented with 0.3 µg/mL colistin (COL), 0.5 mM L-rhamnose and 1 mM β-gal-NONOate (NO), or a combination of both (COL + NO). n = 3 biological replicates, mean +/- S.E.M. **(C)** Growth monitored by absorbance at 500 nm of Δ*fhp* +*lacZ* in LB, supplemented with 1 µg/mL tobramycin (TOB), 0.5mM L-rhamnose and 1mM β-gal-NONOate (NO), or a combination of both (TOB + NO). n = 3 biological replicates, mean +/- S.E.M. **(D)** Growth monitored by absorbance at 500 nm of Δ*norCB* +*lacZ* in LB, supplemented with 1 µg/mL tobramycin (TOB), 0.5mM L-rhamnose and 1mM β-gal-NONOate (NO), or a combination of both (TOB + NO). n = 3 biological replicates, mean +/- S.E.M. **(E)** Growth monitored by absorbance at 500 nm of Δ*fhp* Δ*norCB* +*lacZ* in LB, supplemented with 1 µg/mL tobramycin (TOB), 0.5mM L-rhamnose and 1mM β-gal-NONOate (NO), or a combination of both (TOB + NO). n = 3 biological replicates, mean +/- S.E.M. **(F)** Growth monitored by absorbance at 500 nm of Δ*narGHIJ* +*lacZ* in LB, supplemented with 0.02µg/mL ciprofloxacin (CIPRO), 0.5mM L-rhamnose and 1mM β-gal-NONOate (NO), or a combination of both (CIPRO + NO). n = 3 biological replicates, mean +/- S.E.M. **(G)** Growth monitored by absorbance at 500 nm of Δ*fhp* +*lacZ* in LB, supplemented with 0.02µg/mL ciprofloxacin (CIPRO), 0.5 mM L-rhamnose and 1mM β-gal-NONOate (NO), or a combination of both (CIPRO + NO). n = 3 biological replicates, mean +/- S.E.M. **(H)** Growth monitored by absorbance at 500 nm of Δ*narGHIJ* Δ*fhp* +*lacZ* in LB, supplemented with 0.02 µg/mL ciprofloxacin (CIPRO), 0.5 mM L-rhamnose and 1 mM β-gal-NONOate (NO), or a combination of both (CIPRO + NO). n = 3 biological replicates, mean +/- S.E.M. **(I)** Growth monitored by absorbance at 500 nm of Δ*narGHIJ* Δ*nirS* Δ*norCB* Δ*nosZ* Δ*fhp* +*lacZ* (ΔDENITRO) in LB, supplemented with 0.02 µg/mL ciprofloxacin (CIPRO), 0.5 mM L-rhamnose and 1 mM β-gal-NONOate (NO), or a combination of both (CIPRO + NO). n = 3 biological replicates, mean +/- S.E.M.
